# Uterine natural killer cells promote stromal inflammation and clearance during decidualization: a menstrual effluent-derived model

**DOI:** 10.64898/2026.12.20.774836

**Authors:** Stephanie Busch, Andrew J Shih, Rixsi Herrera, Laurianna Frasson, Houman Khalili, Polona Safaric Tepes, Prodyot K Chatterjee, Amber Seecoomar, Kristine Sadicario, Peter K Gregersen, Christine N Metz

## Abstract

Infertility is a rising global health concern, yet advancements in infertility care are limited by our understanding of healthy human endometrial function. Decidualization of endometrial stromal cells (eSCs) during the mid-secretory phase is essential for embryo implantation and correlates with an influx of uterine natural killer (uNK) cells to the endometrium. However, functional studies of human eSC-uNK cell interactions during decidualization have been restricted by endometrial immune cell inaccessibility. To address this limitation, we developed and validated uNK cell isolation and expansion techniques using menstrual effluent (ME). Cultured ME-derived uNK cells retained surface marker and gene expression phenotypes of decidua-derived dNK cells as assessed by flow cytometry and RNA sequencing methods. Using co-cultures of autologous ME-derived uNK cells and eSCs, we characterized their functional interactions during decidualization. uNK cells localized to decidualizing eSCs and reduced eSC density, suggestive of contact-dependent eSC remodeling. Single cell RNA-sequencing (scRNA-seq) and cell-based assays revealed a pro-inflammatory eSC signature stimulated by uNK cell-derived IFNγ, consistent with previously reported inflammation associated with successful implantation. Together, these results demonstrate uNK cells as regulators of stromal density and eSC inflammation and support ME as an accessible source of expandable uNK cells for studying human endometrial function and fertility.

## INTRODUCTION

Infertility affects 13% of reproductive age women globally and its prevalence has been rising since 1990 (1, 2), yet approximately 15% of infertility cases remain unexplained (1, 3). Numerous reports support endometrial dysfunction as a driver of infertility, particularly within the endometrial immune compartment (1). Unlike most mammals, humans have a menstrual reproductive cycle with progesterone-driven endometrial stromal cell (eSC) decidualization during the mid-secretory phase prior to embryo implantation (4, 5). Understanding cellular interactions during this window is therefore essential for understanding implantation.

The endometrium undergoes substantial remodeling throughout the reproductive cycle (4, 6, 7) with eSC decidualization producing necessary growth factors, nutrients, and extracellular matrix proteins to support embryo implantation (6, 8–10). Decidualization also coincides with the influx of uterine natural killer (uNK) cells, which make up 50-70% of the CD45^+^ cells in the mid-secretory endometrium (11–15). uNK cell functions are not completely understood but have been shown to support decidualization (16), trophoblast invasion (17–19), spiral artery remodeling (20–22), and clearance of senescent decidual cells (23) by indirect cytokine secretion and direct cytolytic activity. Defects in both uNK cells and decidualization are linked to endometriosis (24–27), infertility (9, 10), and recurrent pregnancy loss (28–32), suggesting key involvement in endometrial homeostasis and receptivity. While the window of implantation coincides with an inflammatory state necessary for successful implantation and pregnancy (32–35), the regulatory mechanisms governing this peri-implantation inflammation remain poorly understood. Murine studies identify that uNK cell-derived IFNγ is essential for early pregnancy success (36, 37), but complementary human data are limited. Although recent transcriptomic (38–41) and proteomic (42, 43) atlases have mapped uNK heterogeneity, how uNK cells and eSCs interact to coordinate endometrial inflammation and remodeling remains incompletely understood, largely due to the inaccessibility of primary human uNK cells.

Menstrual effluent (ME), the fluid and endometrial tissue shed from the uterus during menstruation, contains viable stromal and immune cells similar to those of late-secretory phase endometrial biopsies (26, 28, 44–46) and presents a renewable, non-invasive method of obtaining endometrial cells for investigation. In this study, we developed uNK cell isolation and *in vitro* expansion methods using ME to address the need for accessible and abundant uNK cells. We confirmed the similarity of these ME-derived uNK cells to reference decidua-derived dNK cells by surface marker and gene expression. We then established an autologous co-culture system of ME-derived uNK cells and eSCs to investigate functional interactions during decidualization. This novel model addresses a critical need for human uNK cells to investigate cellular interactions within cycling endometrium and provides insight into the regulatory roles of eSC-uNK cell interactions in the healthy endometrium during decidualization.

## RESULTS

### Development of uNK cell isolation and culture methods from menstrual effluent

We collected ME from 56 participants (Table 1, Supplemental Table 1) and purified CD56^+^ CD16^-^ uNK cells by sequential filtration, RBC lysis, negative magnetic selection, then positive magnetic selection (Figure 1A). Resulting freshly isolated CD56^+^ CD16^-^ uNK cells comprised up to 92% of live CD45+ cells by flow cytometry (Figure 1B, Supplemental Figure 1A). The number of uNK cells isolated from each ME sample ranged between 20,000 to 6,000,000 cells (Table 1). For participants who provided multiple ME samples, data are presented only for the first ME sample collected.

**Figure 1:**
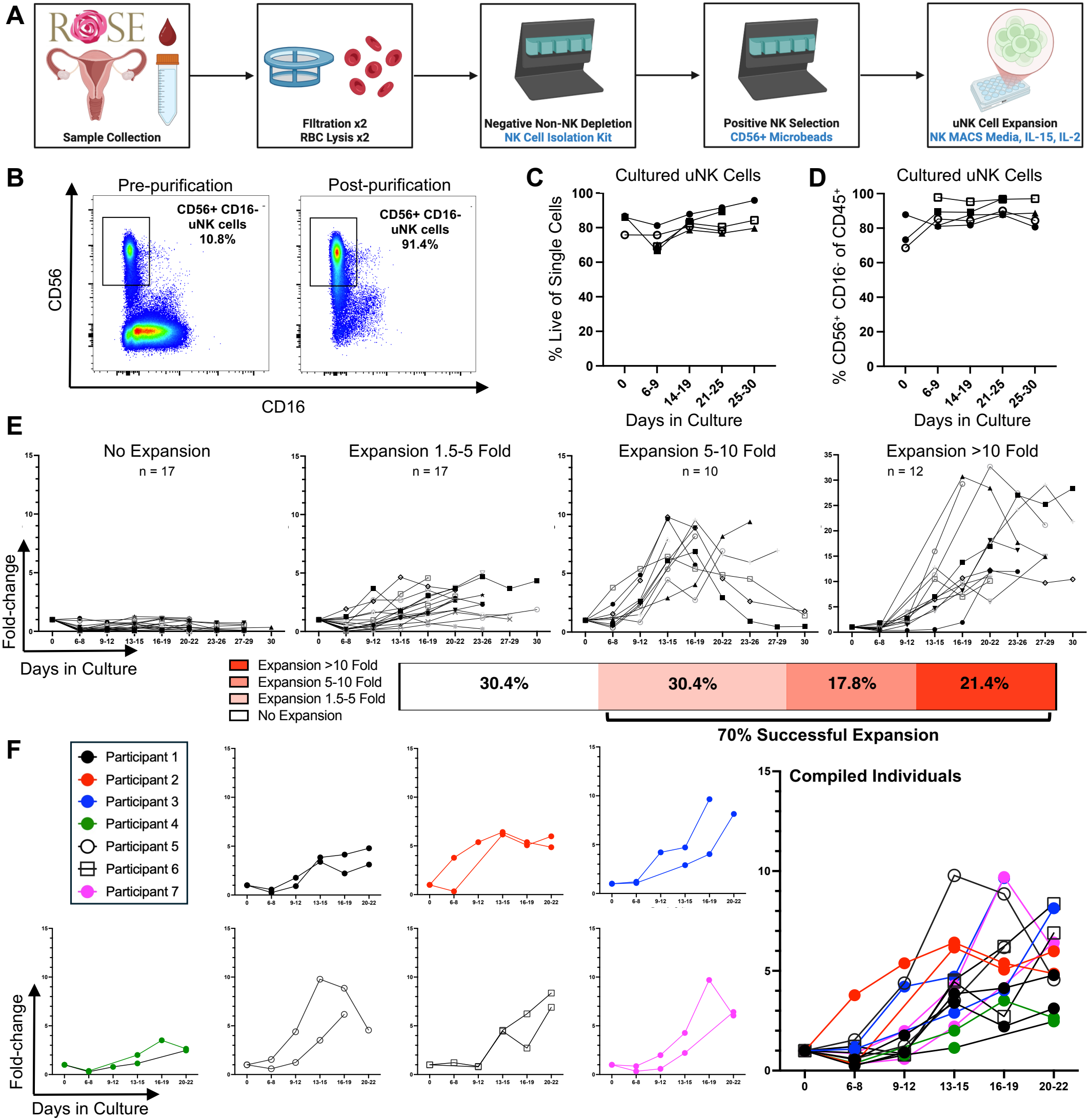
uNK cells can be isolated and expanded from menstrual effluent. **A)** Schematic overview of uNK cell isolation and culture methods. **B)** Flow cytometry verification of enriched CD56^+^ CD16^-^ uNK cells isolated from ME. Samples are gated from live, CD45^+^ cells. Representative plots are shown, n = 3 tested. **C)** Flow cytometry verification uNK cell viability over time in culture. Each line represents an individual participant, total n = 5. **D)** Flow cytometry verification of CD56^+^ CD16^-^ uNK cell surface phenotype over time in culture. Each line represents an individual participant, total n = 5. **E)** uNK cell expansion in culture over time. Data is presented as fold change from the number of live cells initially isolated. Each line represents an individual participant; symbols are distinct participants in each graph. Total n = 56. Lower panel: The bar chart shows the proportion of all individuals per expansion category. **F)** uNK cell expansion in culture from participants who provided multiple ME samples. Each color represents an individual participant. Data is presented as fold change from the number of live cells initially isolated.

**Table 1:** Summary of participant and ME sample characteristics (n = 56)

| **Characteristic** |  | **Frequency** | **Percentage** |
|---|---|---|---|
| Number of uNK Cells Isolated | < 250,000 | 26 | 46.43 |
|  | 250,001 - 500,000 | 14 | 25.00 |
|  | 500,001 - 1,000,000 | 4 | 7.14 |
|  | > 1,000,000 | 12 | 21.43 |
| Median | 292,500 | - | - |
| Culture Expansion | Yes (> 1.5 Fold) | 39 | 69.64 |
|  | No (< 1.5 Fold) | 17 | 30.36 |
| Age of ME Sample (Hours) | 0-11.9 | 20 | 35.71 |
|  | 12-23.9 | 19 | 33.93 |
|  | 24-36 | 13 | 23.21 |
|  | >36 | 4 | 7.14 |
| Median | 16 | - | - |
| Participant Age (Years) | 20-25 | 10 | 17.86 |
|  | 26-30 | 22 | 39.29 |
|  | 31-38 | 24 | 42.86 |
| Median | 29.5 | - | - |
| Hormonal OCP Use | Yes | 11 | 19.64 |
|  | No | 45 | 80.36 |

Purified uNK cells cultured with IL-15 and IL-2 consistently retained viability (Figure 1C, Supplemental Figure 1B) and CD56^+^ CD16^-^ surface phenotype (Figure 1D, Supplemental Figure 1C) over time. Expansion of cultured uNK cells ranged from 0 to 32.7-fold (Figure 1E); successful expansion of cultured uNK cells was defined as >1.5-fold increase in live cell numbers from initial isolation. Approximately 70% of ME-derived uNK cell samples expanded >1.5-fold when cultured, mostly between days 10-20 (Table 1, Figure 1E) with clustering observed (Supplemental Figure 1D). Importantly, uNK cells exhibited consistent participant-specific expansion patterns across multiple menstrual cycles (Figure 1F). Yield and expansion did not correlate with sample age, participant age, or initial uNK cell isolation numbers (Supplemental Figure 2A-D). Hormonal contraceptive use tended to reduce initial uNK cell yield (p = 0.055) and was associated with increased expansion *in vitro* (Supplemental Figure 2E-F). uNK cell preparations with consistent viability between days 16-29 in culture were used for all functional studies. Six uNK cell samples lost viability before day 23 in culture (Figure 1E) and were excluded from functional analysis.

### Cultured ME-derived uNK cells maintain decidual NK (dNK) cell transcriptional phenotypes

We performed single cell RNA-sequencing (scRNA-seq) on paired freshly isolated uNK cells and uNK cells cultured for 18-20 days from the same participants (n=3) (Figure 2A). Samples yielded 32,851 cells after quality control metrics, with 22,354 cells from freshly isolated uNK cells and 10,497 cells from cultured uNK cells. The resulting data was first mapped to a reference dataset by Vento Tormo et al. (39) using label transfer methods to verify the ME-derived uNK cell phenotypes (Figure 2B). This dataset provides classifications of human decidual NK (dNK) cell subsets by scRNAseq from first trimester decidual samples and includes signatures for both peripheral NK (pNK) cells and decidual tissue-derived dNK cells. Overall, both freshly isolated and cultured ME-derived uNK cells mapped strongly to dNK cell subsets. 90.7% of freshly isolated cells and 94.1% of cultured cells mapped to dNK cell identities; 4.5% of freshly isolated and 3.8% of cultured cells mapped to peripheral NK cell identities (Figure 2B). Thus, culture expansion did not increase the proportion of cells mapping to peripheral NK cell identities (Figure 2B). 4.8% of freshly isolated and 2.1% of the cultured cells mapped to non-NK cell identities (Figure 2B) of primarily endothelial, myeloid, and non-NK lymphoid origin (Supplemental Figure 3A-B). After excluding non-NK cells (Supplemental Figure 3A-B), 31,167 cells remained for further uNK cell subset analysis (Figure 2C). Culturing the uNK cells shifted them toward dNK2/dNK3 phenotypes (Supplemental Figure 3C) without increasing peripheral-NK cell identities (Figure 2B).

**Figure 2:**
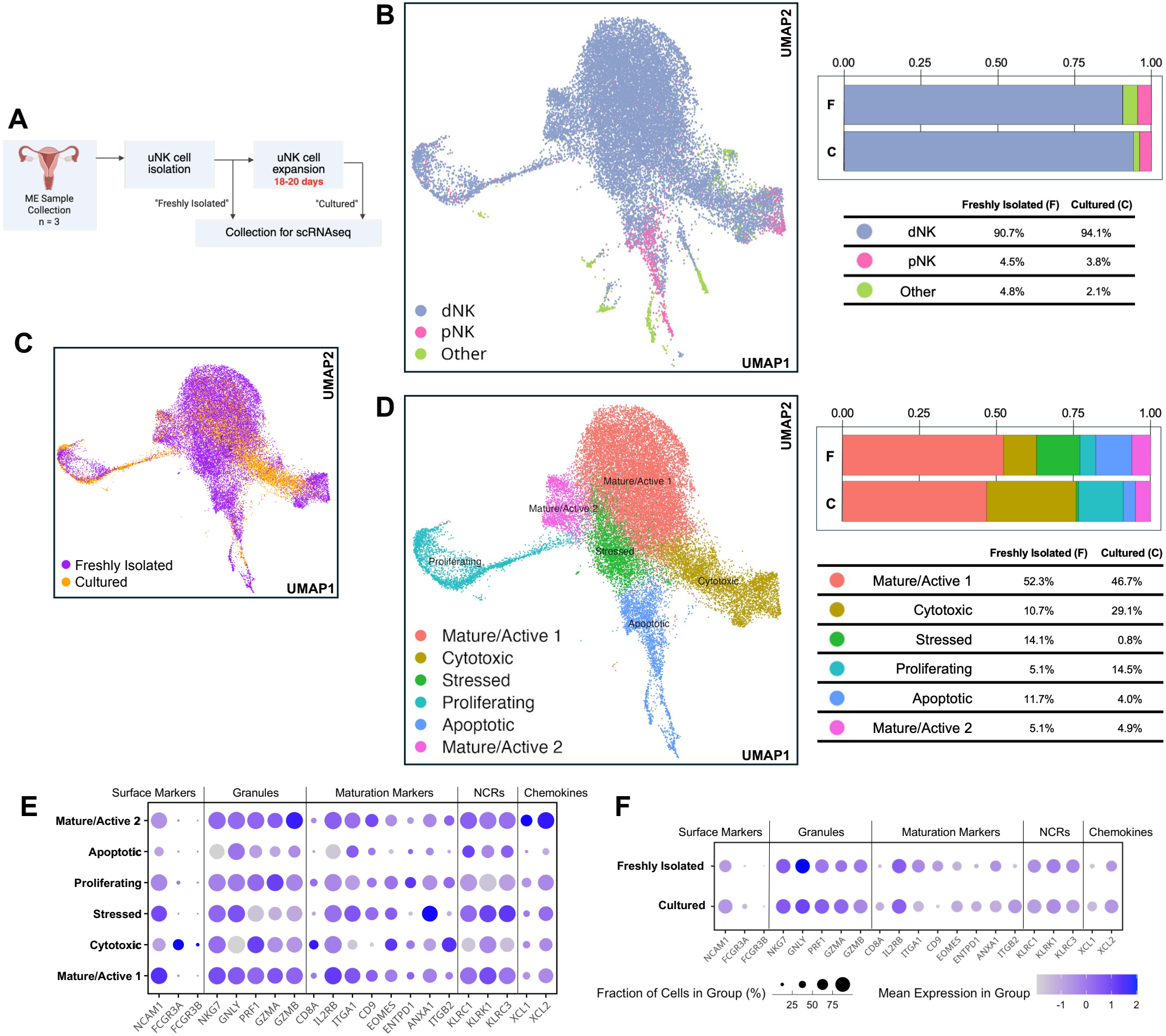
Validation of ME-derived uNK cells by scRNAseq. **A)** Schematic overview of experimental design. **B)** UMAP of Vento Tormo et al. (39) first trimester decidua-derived reference dataset mapped cell identities with map score >0.5. The bar charts and table (right) show the proportion of cells per condition in each reference cluster. F = freshly isolated, C = cultured, pNK = peripheral NK cell, dNK = decidual NK cell. **C)** UMAP of Seurat clusters visualized by sample condition. **D)** UMAP of 31,167 cells using Seurat clusters. 21,389 cells derived from freshly isolated samples and 9,778 derived cells from cultured samples. Clusters were determined using a resolution of 0.25. The bar charts and table (right) show the proportion of cells per condition in each cluster. F = freshly isolated, C = cultured. **E)** Dot plot showing log normalized expression of known uNK cell associated genes across each cluster. Freshly isolated and cultured uNK cells are combined in each cluster. **F)** Dot plot showing log normalized expression of known uNK cell associated genes derived from all freshly isolated uNK cells and all cultured uNK cells, compiled across cluster identities.

Seurat analysis independent of the label transfer identities produced six clusters (Figure 2D), all expressing classical uNK cell genes (39, 40) *NCAM1* (CD56), *GNLY*, *GZMA*, *GZMB*, *NKG7*, *ITGA1* (CD49a), *CD9*, and *KLRC1* (NKG2A) (Figure 2E). These identities represent sub-population gene expression patterns rather than distinct physiologic uNK cell populations. The Mature/Active 1 and Mature/Active 2 clusters were defined by expression of the classical uNK cell genes without other distinguishing features (Supplemental Table 2, Figure 2E). The Cytotoxic cluster showed relatively lower expression of *NCAM1*, *GNLY*, and *ITGA1* with higher *FCGR3A* and *PRF1* expression (Figure 2E, Supplemental Table 2). The Stressed cluster was defined by high heat shock and chaperone transcripts (Supplemental Table 2). The Proliferating cluster expressed high mitosis and DNA replication gene transcripts (Supplemental Table 2). The Apoptotic cluster had the fewest differentially expressed genes overall, with low aggregate canonical uNK gene expression (Figure 2D, Supplemental Table 2).

Overall, the aggregate canonical gene expression was similar across both the freshly isolated and cultured uNK cells, with small increases in *FCGR3A* and *ENTPD1* and a small decrease in *CD9* expression after expansion (Figure 2F). *In vitro* culture increased the proportion of cells within the Proliferating and Cytotoxic clusters and decreased the proportion of cells in the Stressed and Apoptotic clusters (Figure 2E, Supplemental Table 2) but maintained a similar majority of cells in the Mature/Active 1 cluster. The Mature/Active 1 cluster contained the largest proportion of both freshly isolated and cultured uNK cells, with 52.3% of freshly isolated uNK cells and 46.7% of cultured uNK cells (Figure 2D). Thus, culture-expanded uNK cells maintained a similar base of mature uNK cell populations and phenotypes, had reduced proportions of stressed and dying cells, and expressed increased proliferation and cytotoxicity markers compared to freshly isolated uNK cells.

These findings were further supported by bulk RNA-seq of cultured uNK cells expanded for 18-20 days (Supplemental Figure 4A-C). Similar to the scRNA-seq results, cultured uNK cells expressed high levels of *GNLY*, *PRF1*, *NKG7*, *NCAM1*, and *XCL2* without gaining significant *FCGR3A/B* expression (Supplemental Figure 4A-C). Bulk RNA-seq detected *KIR2DL4* as the most highly expressed KIR gene across samples, along with *KIR2SD4*, *KIR2DL2*, *KIR3DL1*, *NKG2A*, and *NCRs1-3* (NKp46, NKp44, and NKp30) (Supplemental Figure 4D), which have been previously identified in dNK cells (47–49).

Together, these data demonstrate that both freshly isolated and cultured ME-derived uNK cells maintain canonical uNK cell gene expression phenotypes. Expansion of ME-derived uNK cells maintains dNK cell transcriptional phenotypes without transformation into pNK cell phenotypes, thus retaining important features for their use in functional autologous eSC-uNK cell co-culture experiments.

### Decidualization induces *IL15* upregulation and uNK cell-mediated eSC clearance

In humans, studies show that *IL15* expression (50–52) and uNK cell numbers (12, 13, 38) are increased in mid-secretory phase endometrial biopsies, yet the interactions between decidualizing eSCs and uNK cells are not well understood. As expected, we show that stimulation of eSCs with cAMP alone and cAMP+MPA significantly increased *IL15* expression by eSCs compared to non-decidualized (vehicle) controls after 24 hours and after 24 and 48 hours of decidualization, respectively (Figure 3A).

**Figure 3:**
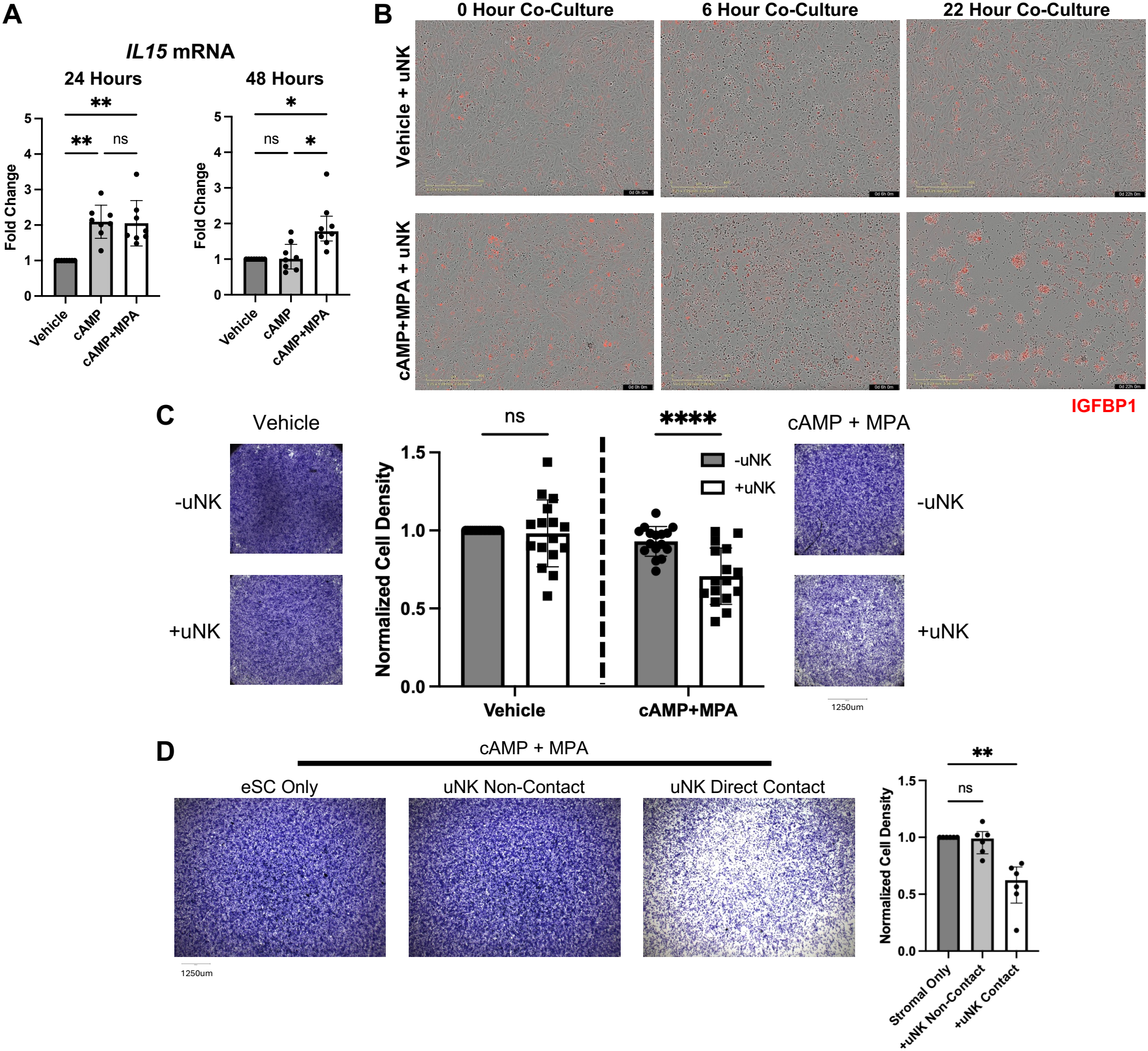
Decidualization induces *IL15* mRNA expression and uNK cell-mediated eSC clearance. **A)** *IL15* expression by eSCs measured by qPCR after 24 and 48 hours treatment with vehicle control, 0.5mM cAMP alone, or 0.5mM cAMP + 10^-7^M MPA to induce decidualization in low serum decidualization media without cytokines. Each data point represents an individual participant, total n = 8. Data are presented as the median with IQR. **B)** Representative still images from fluorescent live imaging of uNK-eSC co-cultures with *mScarlet*-*IGFBP1* promoter-transduced eSCs taken at uNK-eSC co-culture initiation, 6 hours after co-culture initiation, and 22 hours after co-culture initiation. Stitched videos are available in the Supplemental Materials (Supplemental Videos 1-6). n = 3 individuals with participant-matched uNK cells and eSCs. **C)** Quantification and representative images of crystal violet stained eSCs with and without uNK cell co-culture. Each data point represents an individual participant with participant-matched uNK cells and eSCs. Total n = 16. 3 participants took hormones during the cycle of ME collection. Data are shown as mean ± SD. **D)** Quantification and representative images of crystal violet stained eSCs with and without uNK cell co-culture in Transwell experiments. Each data point represents an individual participant with participant-matched uNK cells and eSCs. Total n = 6. Data is shown as median with IQR.

Given this *IL15* upregulation, evidence of IL-15 expression in decidualized tissues (51, 52), and IL-15 receptor complex expression by NK cells (53), we hypothesized that uNK cells interact with eSCs during decidualization. Using an autologous ME-derived eSC-uNK cell co-culture system with an *mScarlet*-*IGFBP1* promoter reporter construct (Figure 3B, Supplemental Videos 1-6), we showed the localization of uNK cells to mScarlet^+^ cAMP+MPA-treated eSCs within 6 hours of co-culture. By 22 hours of co-culture, a reduction in eSC density was observed only in cAMP+MPA treated co-cultures, suggesting that uNK cell-dependent cellular remodeling occurs during decidualization (Figure 3B, Supplemental Videos 1-6).

Crystal violet staining after 24 hours of participant-matched eSC-uNK cell co-culture with and without IL-15 supplementation revealed decreased adherent eSC density only following cAMP +MPA-induced decidualization compared to vehicle-treatment (Figure 3C, Supplemental Figure 5A), without altering IGFBP1 levels (Supplemental Figure 5B). To determine whether the reduced eSC density was mediated by direct cell-cell contact or released factors, non-contact uNK cell co-cultures with decidualizing eSCs were performed with uNK cells separated by a 0.4μm pore Transwell insert. A significant reduction in eSC density was observed only in the direct-contact co-cultures, and no significant reduction in eSC density was found in the non-contact co-cultures (Figure 3D), supporting that uNK cells may mediate eSC remodeling during decidualization in a contact-dependent manner.

### Co-culture of eSCs and uNK cells elicits distinct transcriptional phenotypes

To characterize the reciprocal effects of eSC-uNK cell interactions, we performed scRNA-seq of autologous uNK cells and eSCs cultured alone (mono-cultured) and together (co-cultured) for 6 hours and 24 hours (Figure 4A). All samples were integrated into one object and yielded 163,880 cells following quality control. 111,640 cells derived from mono-cultured conditions and 52,240 cells derived from co-cultured conditions. The resulting data produced twelve distinct clusters (Figure 4B) with uNK cells and eSCs clustering separately as expected. Cluster identities were assigned using the top 20 differentially expressed genes (Supplemental Table 3).

**Figure 4:**
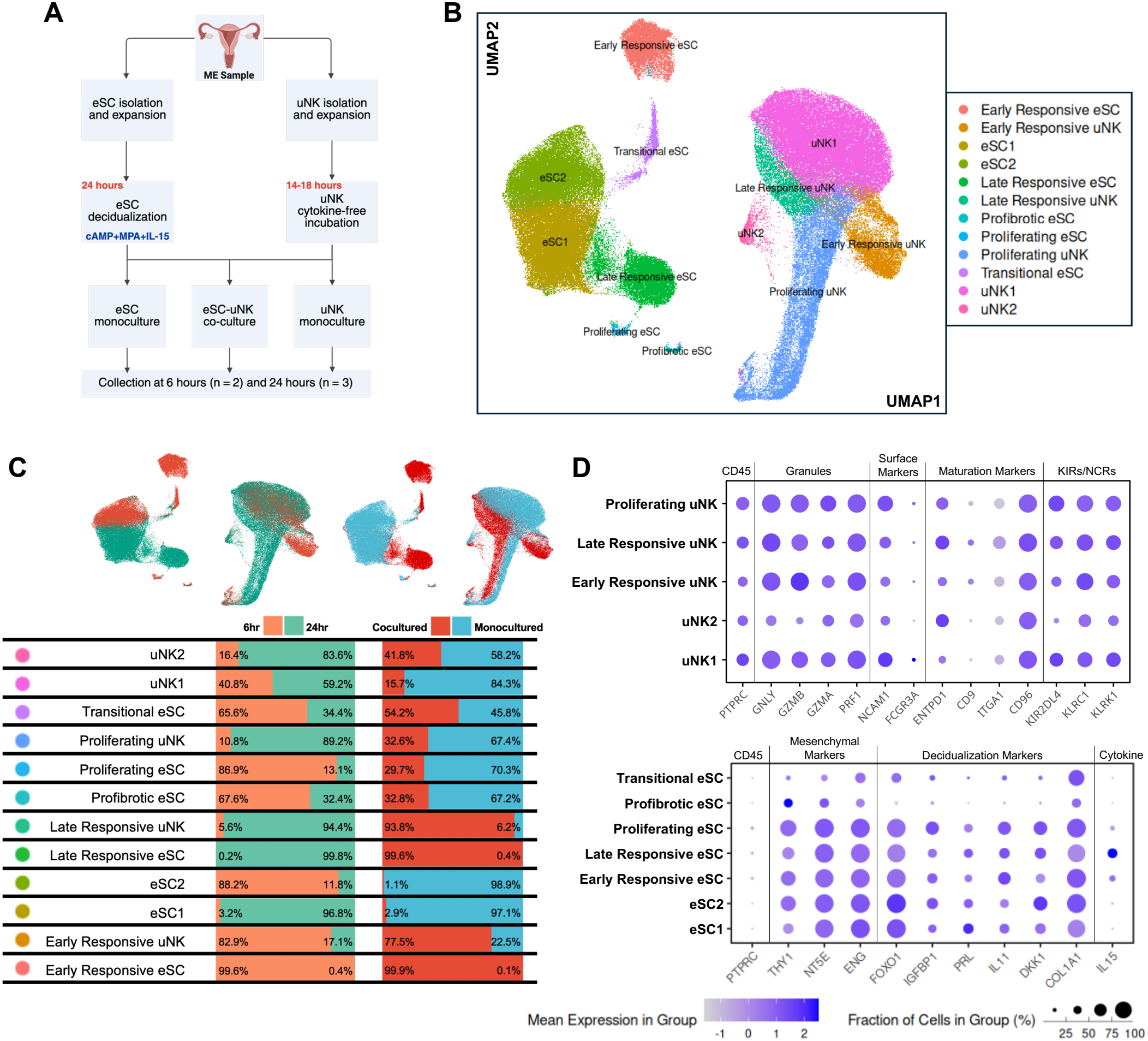
Co-cultured and mono-cultured eSCs and uNK cells exhibit distinct transcriptional responses. **A)** Schematic overview of experimental design using participant-matched eSCs and uNK cells. **B)** UMAP of 163,880 cells from all mono- and co-culture conditions and timepoints using Seurat with clustering resolution 0.3. **C)** Bar charts showing the quantified proportion of cells in each cluster that derive from cells at each timepoint irrespective of culture condition (left) or from each culture condition irrespective of timepoint (right). **D)** Dot plots showing log normalized expression of known uNK cell (top) and eSC (bottom) associated genes across clusters identified as each respective cell type.

Five uNK cell clusters were defined as uNK1, uNK2, Proliferating uNK, Early Responsive uNK, and Late Responsive uNK (Figure 4B). Seven eSC clusters were defined as eSC1, eSC2, Early Responsive eSC, Late Responsive eSC, Transitional eSC, Proliferating eSC, and Profibrotic eSC (Figure 4B). Early and Late designations were assigned based on the contribution to the respective cluster by the 6-hour and 24-hour collection timepoints, respectively (Figure 4C), and the Responsive clusters were designated based on the contribution to the respective cluster by the co-cultured fraction (Figure 4C). Strikingly, co-cultured cells clustered almost entirely separately from mono-cultured cells (Figure 4C) with co-cultured cells forming 77-99% of each Responsive cluster, suggesting marked transcriptional changes following eSC-uNK cell interaction.

All uNK cell clusters expressed core uNK cell marker genes as described above including *NCAM1*, *GNLY*, *GZMB*, *ITGA1*, *KLRC1*, and low *FCGR3A* (Figure 4D). All eSC clusters expressed genes characteristic of decidualizing eSCs including *THY1*, *NT5E*, *ENG*, *FOXO1*, *COL1A1*, *IGFBP1*, and *PRL* (Figure 4D). The uNK1 and uNK2 clusters were defined by canonical uNK gene expression patterns without other distinguishing features (Figure 4D, Supplemental Table 3). Both clusters contained uNK cells from each timepoint and culture condition (Figure 4C). Similarly, the eSC1 and eSC2 clusters were defined by characteristic decidualization markers without other distinguishing features (Figure 4D). The Transitional eSC, Profibrotic eSC, and Proliferating eSC clusters were the smallest clusters and collectively represented <3% of the total cells sequenced. These clusters were defined by differential expression of nonspecific stress-response and actin regulation genes (Supplemental Table 3), likely reflecting aberrant decidualization, and were therefore excluded from gene set enrichment analyses.

Most importantly, the Responsive clusters consisted of primarily co-cultured eSCs and uNK cells (Figure 4B-C) and showed distinct gene expression signatures. All four Responsive clusters retained characteristic eSC and uNK cell phenotypes, respectively, and exhibited increased cytokine, chemokine, and inflammatory regulation gene expression (Supplemental Table 3). The Early Responsive eSC and Late Responsive eSC clusters were associated with cytokine response, interferon response, and chemokine release pathways (Supplemental Table 3). The Early Responsive eSC cluster was defined by *CCL8*, *CXCL10*, *CXCL11*, and *CCL2* expression, and the Late Responsive eSC cluster was defined by *IDO1*, *IL33*, *CSF3*, and *CXCL9* expression (Supplemental Table 3). Notably, inflammatory gene expression patterns appeared only in the clusters comprised of primarily co-cultured cells (Figure 4C), supporting an appearance of pro-inflammatory gene expression in co-cultured decidualized eSCs that persists across timepoints (Figure 4C). Reciprocally, the Early Responsive uNK cluster was distinguished by *IFNG* and other cytokine signaling genes (Supplemental Table 3), and the Late Responsive uNK cluster was distinguished by increased maturation marker (43) expression including *ENTPD1* (Supplemental Table 3). This coexistence of *IFNG* and cytokine signaling gene expression by uNK cells with the inflammatory response expression profile by eSCs in primarily co-cultured clusters suggests an immune-mediated inflammatory crosstalk.

### uNK cells induce inflammatory responses in decidualizing eSCs partly via IFNγ

To further investigate the pro-inflammatory responses by co-cultured eSCs and uNK cells, we performed gene set enrichment analysis (GSEA) by two methods. Both fgsea (54) and escape (55) GSEA methods showed significant upregulation of the Inflammatory Response, Interferon Gamma Response, and IL6/JAK/STAT3 Signaling pathways in the Early Responsive eSC and the Late Responsive eSC clusters (Figure 5A-B). Additional TNFα and IL-6 pathways were upregulated in the Early Responsive eSC and Late Responsive eSC clusters (Supplemental Figure 6A), though less pronounced than the Interferon Gamma Response pathway (Figure 5A-B). Importantly, these inflammatory pathways were upregulated only in the eSC clusters comprised of co-cultured eSCs (Figure 4C) and absent in eSC clusters without exposure to uNK cells.

**Figure 5:**
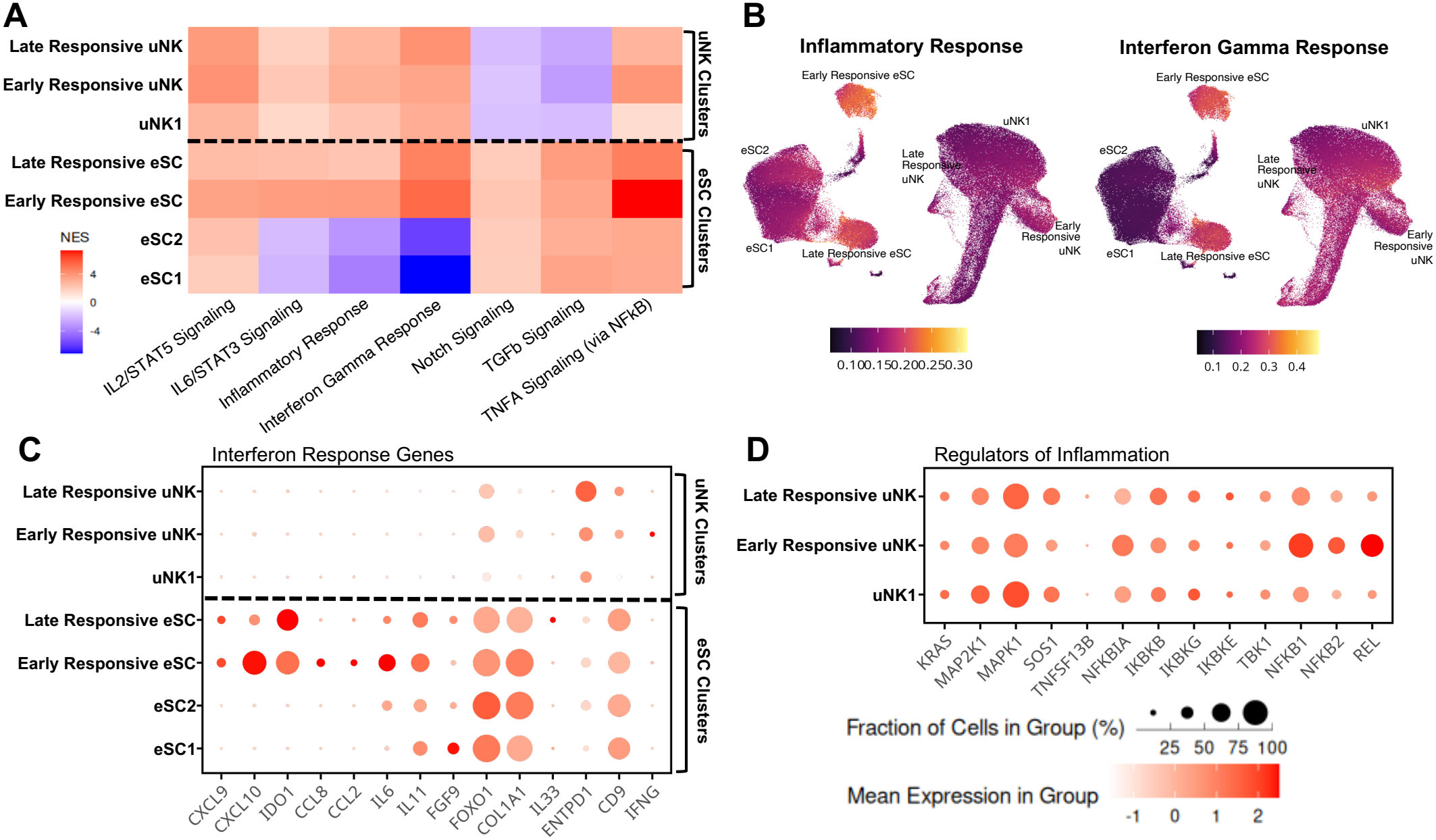
eSCs co-cultured with uNK cells exhibit increased inflammatory response and immune recruitment signatures. **A)** Heatmap showing scaled normalized enrichment of hallmark pathways across clusters calculated with fgsea. **B)** Normalized enrichment scores calculated for individual cells with escape, projected onto UMAP plots. **C)** Dot plot showing log normalized expression of genes associated with inflammation and interferon gamma response. **D)** Dot plot showing log normalized expression of inflammatory regulators in the MAPK and NFκB pathways.

In accordance with upregulation of the Interferon Gamma Response pathway, the Early Responsive eSC and Late Responsive eSC clusters displayed upregulation of several IFNγ-responsive genes including *CXCL10*, *CXCL9*, *CCL8,* and *IDO1* (Figure 5C, Supplemental Table 3), and the Early Responsive uNK cluster displayed upregulation of *IFNG* gene and NFκB pathway genes *NFKB1*, *NFKB2*, and *REL* (Figure 5C-D, Supplemental Table 3). Additional CellChat (56) receptor-ligand pair prediction inferred that CXCL ligands were expressed by eSC clusters with conjugate receptors in uNK cell clusters, and CCL ligands and receptors largely paired within uNK cell populations (Supplemental Figure 6B). Together, these data suggest reciprocal IFNγ and inflammatory-mediated communication between eSCs and uNK cells.

To further investigate the role of IFNγ in chemokine signaling and inflammatory gene expression following eSC and uNK cell interactions, we measured IFNγ release in eSC-uNK cell mono- and co-cultures by ELISA. IFNγ was undetectable in most eSC and uNK cell mono-cultures and significantly increased in eSC-uNK cell co-cultures after 6 and 24 hours of co-culture (Figure 6A), reflecting the scRNA-seq results showing upregulation of *IFNG* following eSC-uNK cell co-culture (Figure 5C). Treatment of decidualized eSCs with recombinant IFNγ for 6 and 24 hours induced the expression of IFN-responsive genes *CXCL9*, *CXCL10*, *IDO1*, *CCL8* (Figure 6B) similar to the pattern seen in the scRNAseq data. This demonstrates that IFNγ induces an inflammatory gene expression profile resembling that of decidualizing eSCs co-cultured with uNK cells.

**Figure 6:**
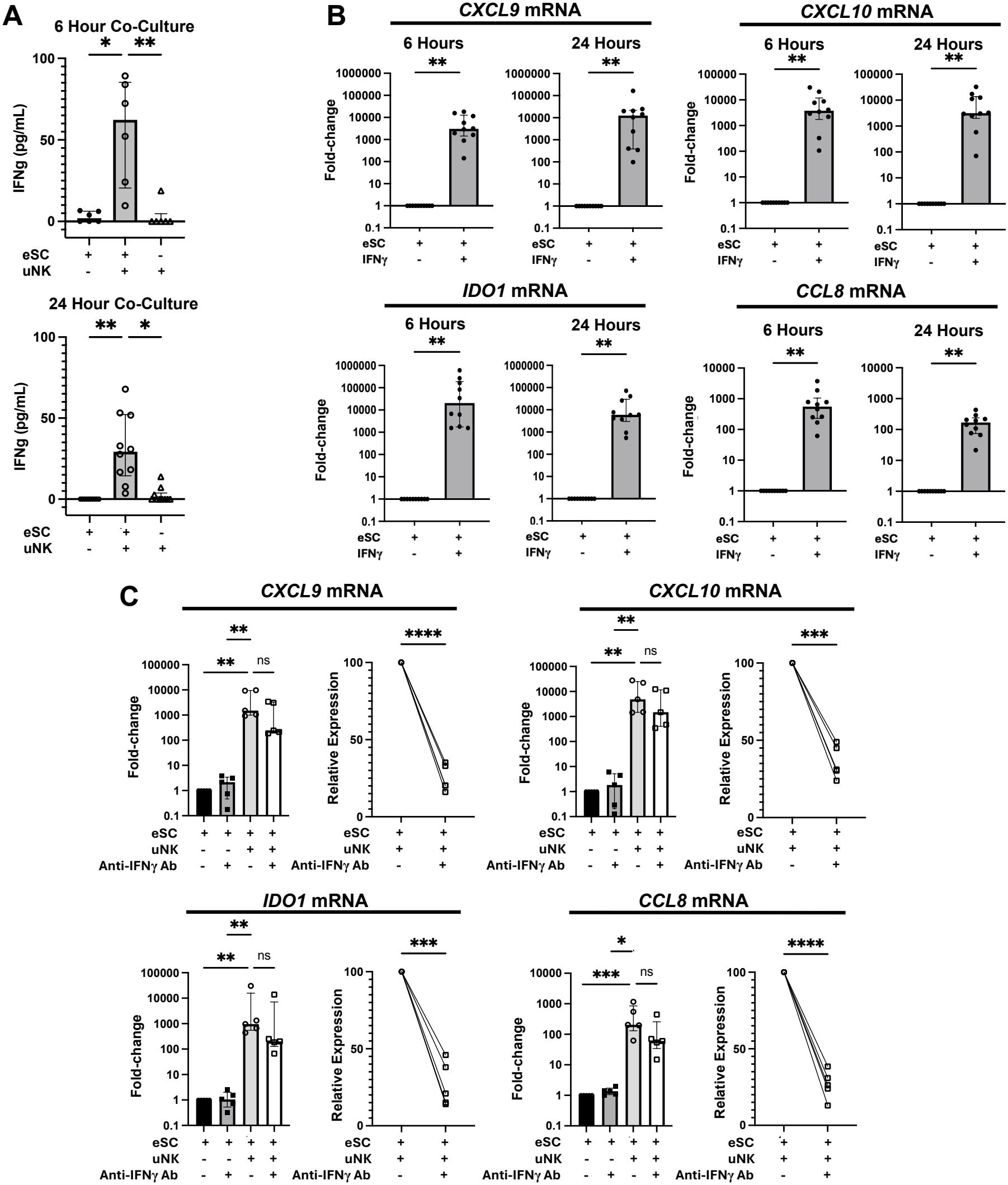
uNK cells release IFNγ and stimulate pro-inflammatory responses in decidualizing eSCs. **A)** Quantification by ELISA of IFNγ in supernatants collected from decidualizing eSCs cultured alone, decidualizing eSCs co-cultured with participant-matched uNK cells, and uNK cells cultured alone for 6 and 24 hours. Each data point represents an individual participant. Total n = 6 at 6 hours and n = 10 at 24 hours. One participant of the 6-hour group and 2 participants of the 24-hour group took hormones during the cycle of ME collection. **B)** Gene expression by decidualizing eSCs following treatment with IFNγ (10ng/mL) for 6 hours and 24 hours. Each data point represents an individual participant. Total n = 10. One participant took hormones during the cycle of ME collection. Data are shown as median with IQR. **C)** Gene expression by decidualizing eSCs cultured alone or co-cultured with participant-matched uNK cells with and without IFNγ neutralizing antibody (Ab). The left panels display housekeeping-normalized fold-change relative to decidualizing eSCs cultured alone. Data are shown as median with IQR. The right panels display housekeeping-normalized gene expression relative to the gene expression within the eSC-uNK co-cultured condition without IFNγ neutralizing antibody, shown as percentage. Each data point represents an individual participant. All co-cultures used participant-matched uNK cells and eSCs. Total n = 5. One participant took hormones during the cycle of ME collection.

To investigate the contribution of uNK cell-derived IFNγ to the eSC inflammatory response, we co-cultured uNK cells with decidualized eSCs in the presence of an IFNγ neutralizing antibody for 6 hours and then measured IFN-responsive gene expression. Similar to the IFNγ treatment experiments, expression of *CXCL9*, *CXCL10*, *IDO1*, and *CCL8* was significantly upregulated in the decidualizing eSCs co-cultured with uNK cells without IFNγ neutralization (Figure 6C).

Likely due to variability between individuals, the IFNγ neutralizing antibody did not significantly reduce the expression of each inflammatory gene in uNK-eSC co-cultures when compared to the non-IFNγ neutralized sample (Figure 6C, left panels). However, when individual co-cultures were normalized within participants to 100% representing gene expression without IFNγ neutralization, the relative expression of all four genes was significantly reduced by IFNγ neutralization in the co-cultures (Figure 6C, right panels) with >50% reduction in each gene measured. Together, these results support that uNK cells release IFNγ when co-cultured with decidualizing eSCs, and that IFNγ is a key mediator of the pro-inflammatory eSC response following eSC-uNK cell interactions.

## DISCUSSION

In this study, we developed novel methods to isolate and expand uNK cells obtained from ME and used them in autologous co-cultures with decidualizing eSCs to elucidate their functional interactions. These methods provide a new approach to studying uNK cell dynamics within the endometrial microenvironment and led to our findings that uNK cells promote inflammation and contact-dependent clearance during eSC decidualization. To our knowledge, this study is the first to use ME as a source of uNK cells for functional *in vitro* studies, offering a non-invasive, high-yield alternative to endometrial biopsies, hysterectomies, and pregnancy terminations as sources of uNK cells.

ME serves as a valuable resource for biologic investigation that can be collected non-invasively from diverse populations, including healthy participants and those with conditions that are not routinely biopsied, such as endometriosis and dysmenorrhea. We demonstrate that live, functional uNK cells can be consistently isolated and expanded from approximately 70% of ME samples, with similar expansion across repeat collections within the same subjects. This reproducibility suggests that uNK cell expansion capacity is an individual-specific trait enabling the identification of responsive and non-responsive individuals for further investigation. Consistent with prior reports (57), oral hormonal contraceptive use reduces the number of uNK cells in ME but did not reduce their expansion in culture. Based on our observations, hormonal contraceptive use should not preclude participants from investigative studies utilizing ME as a source of uNK cells.

Previous studies have demonstrated that uNK cells obtained from ME resemble uNK cells obtained from endometrial biopsies more than they resemble peripheral blood NK cells (44, 58). While it is possible that the IL-2 and IL-15 supplementation necessary for *in vitro* expansion could influence uNK cell characteristics (59), our data remains consistent with previous studies as both freshly isolated and cultured ME-derived uNK cells mapped mainly to decidual rather than peripheral NK cell identities when aligned to a reference dataset (39). Culture expansion shifted uNK cells away from stressed and apoptotic states and toward proliferative and cytotoxic states without increasing peripheral NK cell identities. *In vitro* culture also shifted the uNK cells toward dNK2 and dNK3 identities (Supplemental Figure 3C), consistent with subsets reported in the non-pregnant secretory phase endometrium (12, 40, 60). Overall, ME-derived uNK cells retain the transcriptional and surface phenotypes of biopsy and decidua-derived uNK cells, supporting their use in functional human cell-based models.

The endometrium undergoes substantial remodeling throughout the secretory phase (4, 7). However, the cellular dynamics regulating these structural changes are not well understood. This study presents uNK cells as important regulators of stromal density during decidualization. Importantly, uNK cells are often considered primarily cytokine secreting cells, but our data shows that uNK cells localize to decidualizing eSCs and reduce eSC density without altering IGFBP1 secretion. These results are consistent with previous reports of uNK-mediated clearance of senescent decidual cells (24) and cytotoxic activity against infected decidual and trophoblast cells (65, 66). Together, these data and ours support that uNK cells have tightly regulated cytolytic or cytokine secreting functions that vary depending on the environmental activation signals received. Specific targets of uNK cells during decidualization, including senescent or stressed eSCs, is a pertinent area for future investigation using this novel autologous model of ME-derived uNK cells and eSCs.

Mechanisms regulating uNK cell activation are an important area for exploration. IL-15 is a main driver of NK cell activation, maturation, and proliferation (59, 61, 62) and is upregulated by decidualizing eSCs in our data (Figure 3A) and in previous studies (23, 50, 51). IL-15 is also expressed by endometrial macrophages (40, 63) and epithelial cells (64, 65), potentially increasing IL-15 mediated activation signals in the physiologic endometrium. It is possible that uNK cells are recruited by IL-15-independent or cooperative mechanisms since IL-2, IL-12, and IL-18 are present in the endometrium and activate NK cells (52, 66). However, Brighton et al. reported reduced uNK cell clearance of senescent eSCs when IL-15 was neutralized in co-cultures (23), proposing an important role of IL-15 in uNK cell interactions with eSCs. Given the published role of IL-15 in activating and recruiting NK cells within the periphery, its presence in decidualized tissues, and our results demonstrating increased *IL15* gene expression during eSC decidualization, we hypothesize that IL-15 plays an important role in early endometrial immune signaling, recruitment, and activation. While this study does not directly confirm the mechanistic role of IL-15 in driving eSC remodeling during decidualization, this is a promising area for future investigation.

Our study also demonstrates that uNK cells express and secrete IFNγ in response to eSC interactions (Figure 5C, Figure 6A). IFNγ mediates spiral artery remodeling in murine and human decidua and endometrium (37, 67, 68), and human dNK cells trained by prior pregnancy produce more IFNγ (69). In our model, uNK cells released IFNγ within 6 hours of contact with decidualizing eSCs, suggesting that immune-stromal crosstalk during decidualization could help prime the endometrium for vascular remodeling via uNK cell cytokine release.

We observed a characteristic pro-inflammatory eSC response following uNK cell interaction. Inflammation is necessary for successful embryo implantation in mice (70, 71) and inadequate, excessive, or prolonged endometrial inflammation are all associated with infertility (34, 70), pregnancy loss (72, 73), and reproductive disorders such as endometriosis (74–77) and endometritis (78, 79). Decidualization is associated with acute inflammation (30, 80), and our results show increased *IL6*, *IL11*, and *IL33* gene expression by eSC clusters co-cultured with uNK cells (Figure 5C) similar to previous studies (23, 30, 81). Our data add that uNK cell contact induces an IFNγ-associated response in decidualizing eSCs. We propose that decidualizing eSCs recruit uNK cells, which in turn enhance inflammatory signaling pathways that help prepare the endometrium for embryo implantation (Figure 7). IFNγ is unlikely to be the only driver of the eSC inflammatory signature, but since its neutralization reduced expression of multiple IFNγ target genes by 50%, our data suggests it may be an important mediator.

**Figure 7:**
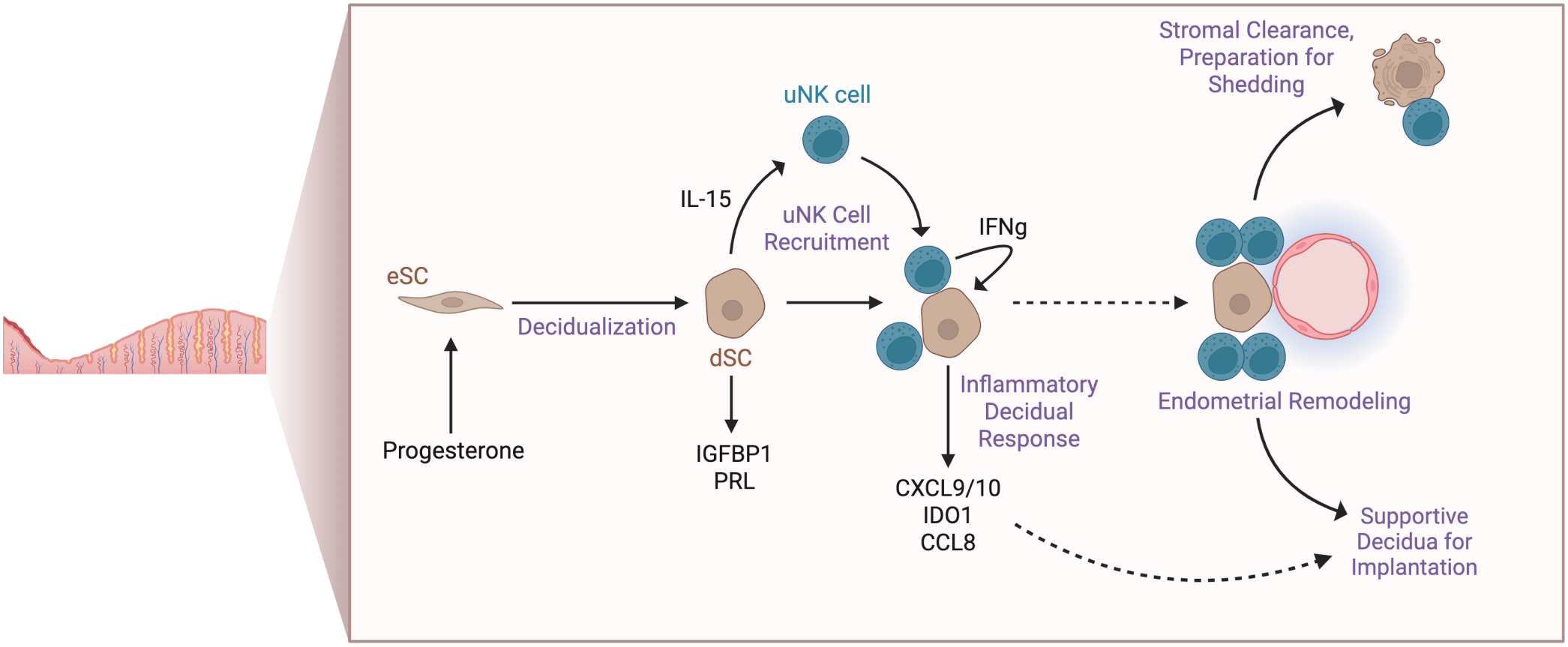
Proposed model of uNK-stromal interactions during decidualization. Decidualizing eSCs increase *IL15* expression and recruit uNK cells. On contact with decidualizing eSCs, uNK cells release IFNγ and mediate eSC clearance, which contribute to an inflammatory eSC response (*CXCL9, CXCL10, IDO1, CCL8*) and stromal changes consistent with remodeling. These processes are hypothesized to support implantation or preparation of the endometrium for shedding (menstruation).

Interestingly, our RNA-seq data shows high uNK cell expression of *KIR2DL4* (Supplemental Figure 4D), an NK receptor known to bind HLA-G (82) on fetal trophoblast. These findings suggest additional mechanisms of immune modulation during embryo implantation and support regulated inflammation as an important component of female fertility that will be an interesting area for future investigation as *in vitro* implantation models progress.

While our results describe novel methods and functional insights, we acknowledge the limitations of our study. Our co-culture system uses only two cell types in a two-dimensional format and omits uterine macrophages, epithelial cells, and fetal trophoblast, which also shape endometrial receptivity and immune signaling (48). This simplification limits assessment of the full *in vivo* impact of uNK cell-driven remodeling and inflammation but allows detailed examination of eSC-uNK cell interactions. ME also contains macrophages, endothelial cells, and epithelial cells (24, 44), and methods can be further developed to investigate these cell types using ME. Three-dimensional endometrial organoid and implantation models are rapidly advancing (40, 83–86), including models derived from ME (45). Future work combining our uNK cell isolation methods with these more complex systems could yield more complete endometrial model systems to study the full impact of the pro-inflammatory and remodeling effects by uNK cells that our data supports.

In conclusion, our results demonstrate the remarkable utility of ME as a non-invasive source of expandable uNK cells and reveal functional eSC-uNK cell interactions during decidualization (Figure 7). Our data support a model in which uNK cells localize to decidualizing eSCs and contribute to both contact-dependent eSC clearance and IFNγ-mediated inflammatory responses. We hypothesize that these interactions contribute to a supportive decidua for embryo implantation or begins processes for endometrial shedding during menstruation, dependent on the physiologic context. Overall, this ME-derived autologous human eSC-uNK cell co-culture model provides an accessible platform for studying immune–stromal interactions in endometrial disorders and for investigating fundamental mechanisms of human reproduction.

## METHODS

### Sex as a biological variable

Menstruation is a biological process exclusive to females, therefore all menstrual effluent (ME) specimens in this study were obtained from female participants.

### Participant selection

Participants were enrolled in the IRB-approved ROSE study (#13-376A) at Northwell. Menstruating females were between the ages of 20-38 years with BMI between 18.5-24 (kg/m^2^) and no known history of polycystic/polyendocrine metabolic ovarian syndrome (PCOS/PMOS), pelvic inflammatory disease, or surgical diagnosis of endometriosis. Participants were not excluded based on hormonal contraceptive use during the cycle prior to ME collection. Individual experiments indicate the number of participants using hormones during the cycle of collection.

### Menstrual effluent (ME) collection

Menstrual effluent (ME) samples were collected from 56 individual ROSE study participants across 104 menstrual cycles between June 2023 and May 2025. ME was collected at home for 6-12 hours during peak flow on days 1 or 2 of the menstrual cycle using a menstrual cup provided by Diva International. Day 1 was defined as the first day of bright red menstrual bleeding and collection timing was based on previous studies that optimized endometrial cell yields (28, 44). Samples were shipped on ice packs in a 50mL conical with 100uL penicillin/streptomycin (Thermo Fisher) and 40uL Normocin^®^ (Invivogen), as previously described (24, 26, 87). Samples were processed within 48 hours of collection.

### Isolation and culture of endometrial stromal cells from menstrual effluent

Endometrial stromal cells (eSCs) were isolated and cryopreserved from ME samples as previously described (24, 81, 87). eSCs were cultured in maintenance media (DMEM (Gibco/Thermo Fisher) containing 10% mesenchymal stem cell (MSC)-FBS (Thermo Fisher), 1% L-glutamine (Gibco/Thermo Fisher), 1% penicillin/streptomycin, 0.1 mg/mL Normocin^®^) and used between passages 1-4.

### Isolation of uterine natural killer (uNK) cells from menstrual effluent

Blood clots and tissue fragments were removed by adding 5mL DMEM to the ME sample and sequentially straining through a 100µm filter then a 40µm filter. Filtered cells were pelleted by centrifugation (400g, 5 minutes). Red blood cells were lysed with 10mL 1x BD PharmLyse red blood cell (RBC) lysis buffer (BD Biosciences) at RT for 5 minutes, then quenched with 10mL PBS+2%FBS. The cells were pelleted by centrifugation (400g, 5 minutes) and RBC lysis was repeated. The cells were pelleted by centrifugation (400g, 5 minutes), resuspended in 10mL PBS+2%FBS, and passed through a 30µm filter. Uterine natural killer (uNK) cells were then enriched by negative selection using the Human NK Cell Isolation Kit (Miltenyi, #130-092-657) according to kit instructions. uNK cells were then further purified by positive selection using Human CD56+ Microbeads (Miltenyi, #130-050-401) according to kit instructions. Cells were counted by hemocytometer with trypan blue viability dye. The enriched uNK cells were pelleted centrifugation (400g, 5 minutes) and resuspended in culture media as described below.

### *In vitro* culture of uterine natural killer (uNK) cells derived from menstrual effluent

Enriched uNK cells were resuspended at up to 5x10^5^ live cells/mL in complete NK MACS media: NK MACS medium (Miltenyi, #130-114-429) containing 5% Human AB Serum (Millipore Sigma, #H6914), 1% NK MACS supplement (Miltenyi, #130-114-429), 1% penicillin/streptomycin, 0.1 mg/mL Normocin^®^ with 500IU/mL human IL-2 (Miltenyi, #130-097-745) and 140IU/mL human IL-15 (Miltenyi, #130-095-762). IL-15 and IL-2 were added freshly to the media at the time of use. Cells were plated in wells of 24-well tissue culture-treated plates (Falcon) at 1mL/well. uNK cell preparations with >5x10^5^ viable uNK cells were plated in multiple wells with 1mL/well.

Isolated uNK cells were cultured undisturbed until day 7. Starting on day 7, 200µL complete NK MACS media was added to each well and a 20% volume media change was performed every 2-3 days without removing uNK cells from the wells. Live uNK cells were counted as described above every 2-3 days and maintained at a density of up to 1.5x10^6^ live cells/mL. When uNK density exceeded 1.5x10^6^ cells/mL, they were subcultured in additional wells by adding fresh complete NK MACS media to reach a density of 1x10^6^ cells/mL. uNK cells were expanded in culture for up to 30 days and used for experiments between days 16-29 of initial culturing.

### Decidualization assays

Decidualization of eSCs was performed as previously described (24, 81). Briefly, passage 1-4 eSCs were plated to confluence at a density of 2.5x10^5^ cells/mL in 96 well plates (100µL/well) or 24 well plates (1mL/well) in duplicate wells. eSCs were allowed to adhere for 4-6 hours before media was changed to low serum decidualization media (DMEM containing 2% MSC-FBS, 1% L-glutamine, 1% penicillin/streptomycin, 0.1mg/mL Normocin^®^) with IL-15 (140IU/ mL) unless otherwise specified per experiment and incubated overnight. Decidualization was then induced by the addition of 0.5mM cAMP (Sigma Aldrich) and 0.1µM MPA (Sigma Aldrich) for 24 or 48 hours, per experiment. Decidualized cells and cell-free supernatants were collected for downstream analyses. Decidualization was measured by ELISA for IGFBP1 protein (R&D Systems, #DY871) using cell-free supernatants as described previously (81, 87).

### eSC-uNK cell co-cultures

Paired uNK cells and eSCs were obtained from the same ME sample of each participant and used as individual replicates. Passage 1-4 eSCs were plated and decidualized as described above. One day prior to addition to the co-cultures, uNK cells were removed from expansion culture, washed with PBS, and incubated overnight (14-18 hours) in complete NK MACS media without IL-2 or IL-15. After 24 hours of eSC decidualization and 14-18 hours of uNK cell incubation without cytokines, uNK cells were washed with PBS and resuspended in low serum decidualization media with 140IU/mL (5ng/mL) IL-15 unless otherwise specified per experiment. uNK cells were added at a 1:2 uNK:eSC ratio to the decidualizing eSCs without removing or adding additional cAMP±MPA. Equal volume low serum decidualization media without uNK cells was added to negative control wells. For non-contact co-culture experiments, 250µL media was removed from each well prior to adding the uNK cells or media control to accommodate the 0.4µm pore Transwell (Corning) chamber volume. uNK cells and eSCs were co-cultured for 6 or 24 hours before analysis as specified per experiment. Cell-free supernatants were harvested and frozen at -80°C. Adherent cells were washed with PBS, fixed with 3% paraformaldehyde, and stained with 0.5% crystal violet unless otherwise noted. Images were taken on an EVOS M7000 microscope at 4x magnification. Adherent cell density was quantified by dissolving the crystal violet stain in methanol and measuring absorbance in a plate reader at 570nm.

### Bulk RNA sequencing and analysis

Total cellular RNA was isolated from expanded uNK cells after 18-20 days of culture from control participants (n = 3) who were not using hormones during the cycle of ME collection. RNA was isolated using the Qiagen RNeasy Plus Mini Kit and quality checked on a 2100 BioAnalyzer using an RNA High Sensitivity chip (Agilent); samples with RNA integrity number (RIN) greater than 7.5 were used. RNA sequencing libraries were prepared according to the Illumina TruSeq Stranded mRNA manufacturer’s protocol. Sequencing was performed on a NovaSeq Instrument and the raw image files were de-multiplexed and converted to FASTQ files using Illumina’s bcl2fastq BaseSpace App. The FASTQ files were aligned to the GRCh38 human reference genome from GENCODE (88) using the STAR2 (89) aligner and the digital gene counts quantified using HTSeq. Top expressed genes were calculated by FPKM using HTSeq.

### Sample processing for single cell RNA sequencing (scRNA-seq)

Samples were prepared using the 10x Chromium Next GEM Single Cell Fixed RNA Sample Preparation Kit (10x Genomics, #10000414) for single cell RNA sequencing (scRNA-seq) according to manufacturer’s instructions.

For the experiment comparing freshly isolated uNK cells to cultured uNK cells, uNK cells were isolated from n = 3 control participants who did not use hormones during the cycle of ME collection. uNK cells were isolated as described above. Upon uNK cell isolation, half of the isolated cells were fixed immediately in 1x Fixation Buffer and half were expanded in culture for 18-20 days, washed with PBS, then fixed in 1x Fixation Buffer. Samples were fixed for 22 hours at 4°C, pelleted at 800g for 5 minutes, then resuspended in 1x Quenching Buffer. 0.1 volumes of warmed enhancer were added and glycerol was added to a final concentration of 10% according to kit instructions. Samples were stored at -80°C until processing for library generation.

For the experiment comparing co-cultured and mono-cultured uNK cells and eSCs, ME-derived uNK cells and eSCs from participants who did not use hormonal contraceptives during the cycle of ME collection were isolated, expanded, and either mono-cultured or co-cultured as described above for 6 hours (n = 2) or 24 hours (n = 3) with 140 IU/mL IL-15, then harvested for fixation. uNK-only and eSC-only conditions received equal-volume media substitutions as described above. Cells were harvested 6 or 24 hours after co-culture induction by collecting the media, washing with PBS, releasing adherent cells with Trypsin-EDTA, quenching with eSC culture media, washing with PBS, and pooling each fraction per condition. Harvested cells were pelleted and resuspended in 1x Fixation Buffer. Samples were fixed for 22 hours at 4°C then pelleted at 800g for 5 minutes and resuspended in 1x Quenching Buffer. 0.1 volumes of warmed enhancer were added and glycerol was added to a final concentration of 10% according to kit instructions. Samples were stored at -80°C until processing for library generation.

### Single cell RNA sequencing library generation and analysis

Fixed frozen cells were thawed at RT, centrifuged at 900g for 5 minutes and resuspended in 0.5X PBS with 0.02% BSA and 0.2U/µL RNase Inhibitor (Sigma). Cells were counted and hybridized for 22 hours with human WTA probes (10x Genomics, BC001-BC016). The next day, cells were counted, washed, and pooled according to the User Guide for Fixed RNA Profiling for Multiplex Samples (10x Genomics, PN-1000414). Final libraries were constructed following the manufacturer’s protocol and quality assessed on a 2100 BioAnalyzer using a DNA High Sensitivity chip (Agilent). Sequencing was done at MedGenome (Foster City, CA) on a Novaseq Instrument (Illumina) to a minimum depth of 10,000 mean reads per cell. FASTQ files were demultiplexed and aligned to the GRCh38 transcriptome using the Cell Ranger pipeline (10x Genomics, v.8.0.1). Cells included in the analysis had a mitochondrial gene expression ratio of less than 10%, RNA count/cell < 75000, and RNA features/cell between 200-7500. Downstream analysis was performed using Seurat v4.0 (90).

For the experiment comparing freshly isolated to cultured uNK cells, the dataset was split by participant and condition and corrected for specific batch effects using the CCA method. Principal component analysis (PCA), uniform manifold approximation and projection (UMAP), and clustering with resolution 0.25 were performed on the integrated dataset, and clusters were identified using canonical markers for uNK cells and eSCs as previously defined (26, 39).

Cluster identities were refined using the top 20 differentially expressed genes identified by the FindAllMarkers function. Comparisons to previously defined uNK and dNK cell subsets were performed by importing a reference dataset from Vento Tormo et al. (39), then transferring identified anchors using the TransferData function of Seurat to generate prediction scores mapped to each reference. Annotations were filtered for a mapping score greater than 0.5.

For the experiment comparing co-cultured and mono-cultured uNK cells and eSCs, the dataset was split by participant and corrected for specific batch effects using Harmony (91). PCA, UMAP, and clustering with resolution 0.3 were performed on the integrated dataset, and clusters were identified using the top 20 differentially expressed genes identified by the FindAllMarkers function. Differentially expressed genes between individual clusters were determined using the FindMarkers function with a minimum of 10% expression across the cluster. Two proliferating uNK cell clusters were merged into one due to minimal physiologic difference in gene expression profiles. Gene set enrichment analysis was performed in a pseudobulk fashion using the fgsea and escape (55) packages. Receptor-ligand inference was performed with the CellChat (56) package.

### Fluorescent *IGFBP1* reporter construct transduction

The *mScarlet-IGFBP1* promoter reporter plasmid was generated as described in Safaric Tepes et al., manuscript in preparation. The plasmid construct is shown in Supplemental Figure 7. The *mScarlet*-*IGFBP1* reporter plasmid vector was used to produce lentiviral particles for eSC transduction. Lentiviral particles were produced by transfecting HEK293T cells (ATCC) with the IGFBP1 plasmids and 3rd-generation packaging plasmids (pMDLg/pRRE, pRSV/REV, pMD2.G) using lipofectamine 2000 (Thermo Fisher) in Opti-MEM II media. HEK293T media was changed to low serum decidualization media 24 hours after plasmid transfection and virus was harvested 48 hours after the media change. Virus-containing media was passed through a 0.45µm filter and stored at -80⁰C.

Prior to lentiviral transduction, eSCs were plated as described above and incubated overnight in low serum decidualization media. The media was removed and 1mL of virus-containing media was added to the eSCs and incubated for 24 hours. After 24 hours of transduction, the virus was removed, eSCs were washed twice, and 1mL fresh low serum decidualization media with IL-15 (140IU/mL) was added to each well. The transduced eSCs were incubated overnight, and decidualization was induced the next day with cAMP+MPA, as described above.

### IncuCyte^®^ live imaging

Live imaging experiments were performed using an IncuCyte**^®^** SX5 imaging system (Sartorius). eSC-uNK cell co-cultures were assembled 24 hours after the start of eSC decidualization using eSCs transduced with the fluorescent *IGFBP1* reporter as described above. Images were captured using the Orange/Green/NIR filter at 10x magnification every 30 minutes for 22 hours beginning within 30 minutes of uNK cell addition. Videos were generated using built-in IncuCyte**^®^** software functions (Sartorius).

### IFNγ stimulation and IFNγ neutralization studies

For IFNγ stimulation experiments, eSCs were plated in duplicate in 96-well plates and decidualized for 24 hours as described above. Recombinant human IFNγ protein (R&D Systems, #285-IF-100) was added in low serum decidualization media to a final concentration of 10ng/mL based on previous IFNγ studies in fibroblasts (92) for 6 or 24 hours before collection. Equal volume low serum decidualization media was added to control wells. Cell-free supernatants and adherent cells were harvested and stored at -80⁰C until ELISA and qPCR analyses.

For IFNγ neutralization experiments, eSCs were seeded in duplicate in 96-well plates and decidualized for 24 hours as described above. IFNγ-neutralizing antibody (R&D Systems, #AF-285-SP) or media control was added at a final concentration of 1µg/mL based on manufacturer’s instructions for the final 1 hour of decidualization before the addition of uNK cells to the co-culture system. Autologous uNK cells were prepared and added at a 1:2 uNK:eSC ratio as described above and co-cultured with eSCs ± neutralizing antibody for 6 hours before collection. Cell-free supernatants and adherent cells were harvested and stored at -80⁰C until ELISA and qPCR analyses.

### Flow cytometry

Single cell suspensions were stained with fluorochrome-conjugated antibody panels described in Supplemental Table 4. Samples were acquired on an LSR-Fortessa flow cytometer and analyzed using FlowJo v9 software.

### ELISA protein quantification

Cell-free supernatants were collected from decidualized eSCs at timepoints described above and frozen at -80°C until protein quantification. Supernatants were assayed in duplicate using IGFBP1 (R&D Systems, #DY871) and IFNγ (R&D Systems, #DY285B) ELISA kits per manufacturer’s instructions. Protein data are shown as pg/mL.

### qRT-PCR Analysis

eSCs were washed with cold PBS, aspirated dry, and frozen at -80°C until cell lysis. Cell lysis, reverse transcription, and real-time PCR reactions were performed using the Cells-to-CT 2-Step kit with TaqMan (Thermo Fisher, #4399002) according to manufacturer instructions. qPCR probes are described in Supplemental Table 5. Real-time PCR reactions were run according to Cells-to-CT manufacturer parameters on a ViiA 7 Real Time PCR System (Applied Biosystems) instrument for 40 cycles. Relative changes in gene expression were calculated relative to the *UBE2D2* housekeeping gene (93) using the 2^-ΔΔCt^ fold-change method. For samples with undetectable gene expression after amplification, we assigned 40 cycles as the detected amplification level if needed for analysis purposes. This occurred in three non-stimulated control samples for *CXCL9* gene expression.

### Statistics

Statistical analysis and graphical representation were performed in GraphPad Prism 9.0. Data that met normality and variance criteria for parametric testing was assessed by multiple paired t tests or one-way ANOVA as indicated with appropriate post-testing. Normality was assessed using the Shapiro-Wilk test. Data that did not meet criteria for parametric testing was assessed by Friedman Tests or Wilcoxon Signed Rank Tests as indicated, with appropriate post-testing.

Results are presented as the mean ± standard deviation for parametric data and as the median ± interquartile range for non-parametric data. Regression lines were calculated as simple linear regression (r^2^) or semi-log regression (R^2^) using least squares fit. Individual data points represent the mean of each subject’s replicate data. Significance was determined as p ≤ 0.05 (ns = not significant, *p < 0.05; **p < 0.01; ***p < 0.001; ****p<0.0001).

## Study approval

This study was conducted with the approval from the Institutional Review Board of Northwell Health (IRB #13-376A). Written informed consent was received from menstruating participants prior to enrollment in the Research OutSmarts Endometriosis (ROSE) study at the Feinstein Institutes for Medical Research (FIMR) in accordance with IRB protocols. Participants consented to collect and provide their ME for uterine health research.

## Data availability

Processed scRNA-seq and bulk RNAseq datasets will be deposited in the National Center for Biotechnology Information/Gene Expression Omnibus (GEO) at the time of publication. Other data and materials are available upon request.

## Author Contributions

Study design was contributed by SB, AJS, PKG, and CNM. Experiments were conducted by SB, RH, LF, and PST. Data were acquired by SB, RH, LF, HK, and PKC. Analyzing data was contributed by SB, AJS, and CNM. Reagents were provided by HK, PST, AS, and KS. SB and CNM wrote the original draft. SB, AJS, RH, LF, HK, PST, PKC, AS, KS, PKG, and CNM reviewed and edited the manuscript.

## AI Statement

The authors declare that no AI tools were used in the original research for or writing of this article.

## Acknowledgments

We thank all funding agencies as listed above for their support of this multidisciplinary work. We thank all ROSE study participants for their generosity and dedication. We thank Diva International for their generous donation of menstrual cups. We thank the FIMR Flow Cytometry Core, Genomics Core, and Biorepository staff for providing the infrastructure, equipment, and materials to support our analyses.

## REFERENCES

1. Farquhar CM, et al. Female subfertility. Nature Reviews Disease Primers. 2019;5(1):7.

2. Cox CM, et al. Infertility prevalence and the methods of estimation from 1990 to 2021: a systematic review and meta-analysis. Human Reproduction Open. 2022;2022(4).

3. Carson SA, and Kallen AN. Diagnosis and Management of Infertility: A Review. Jama. 2021;326(1):65–76.

4. Critchley HOD, et al. Physiology of the Endometrium and Regulation of Menstruation. Physiological Reviews. 2020;100(3):1149–1179.

5. Bellofiore N, and Evans J. Monkeys, mice and menses: the bloody anomaly of the spiny mouse. J Assist Reprod Genet. 2019;36(5):811–817.

6. Salamonsen LA, et al. Cyclical endometrial repair and regeneration. Development. 2021;148(17).

7. Hawkins SM, and Matzuk MM. The Menstrual Cycle. Annals of the New York Academy of Sciences. 2008;1135(1):10–18.

8. Okada H, et al. Decidualization of the human endometrium. Reprod Med Biol. 2018;17(3):220–227.

9. Muter J, et al. The Role of Decidual Subpopulations in Implantation, Menstruation and Miscarriage. Front Reprod Health. 2021;3:804921.

10. Gellersen B, and Brosens JJ. Cyclic decidualization of the human endometrium in reproductive health and failure. Endocr Rev. 2014;35(6):851–905.

11. Zondervan KT, et al. Endometriosis. N Engl J Med. 2020;382(13):1244–1256.

12. Whettlock EM, et al. Dynamic Changes in Uterine NK Cell Subset Frequency and Function Over the Menstrual Cycle and Pregnancy. Front Immunol. 2022;13:880438.

13. Male V, and Moffett A. Natural Killer Cells in the Human Uterine Mucosa. Annu Rev Immunol. 2023;41:127–151.

14. Flynn L, et al. Menstrual cycle dependent fluctuations in NK and T-lymphocyte subsets from non-pregnant human endometrium. Am J Reprod Immunol. 2000;43(4):209–217.

15. Gaynor LM, and Colucci F. Uterine Natural Killer Cells: Functional Distinctions and Influence on Pregnancy in Humans and Mice. Front Immunol. 2017;8:467.

16. Zhang Y, et al. Crosstalk between human endometrial stromal cells and decidual NK cells promotes decidualization in vitro by upregulating IL-25. Mol Med Rep. 2018;17(2):2869–2878.

17. Xu L, et al. Crosstalk Between Trophoblasts and Decidual Immune Cells: The Cornerstone of Maternal-Fetal Immunotolerance. Front Immunol. 2021;12:642392.

18. Li Q, et al. Human uterine natural killer cells regulate differentiation of extravillous trophoblast early in pregnancy. Cell Stem Cell. 2024;31(2):181–195.e189.

19. Moffett A, and Shreeve N. Local immune recognition of trophoblast in early human pregnancy: controversies and questions. Nat Rev Immunol. 2023;23(4):222–235.

20. Smith SD, et al. Evidence for immune cell involvement in decidual spiral arteriole remodeling in early human pregnancy. Am J Pathol. 2009;174(5):1959–1971.

21. Robson A, et al. Uterine natural killer cells initiate spiral artery remodeling in human pregnancy. Faseb j. 2012;26(12):4876–4885.

22. Hazan AD, et al. Vascular-leukocyte interactions: mechanisms of human decidual spiral artery remodeling in vitro. Am J Pathol. 2010;177(2):1017–1030.

23. Brighton PJ, et al. Clearance of senescent decidual cells by uterine natural killer cells in cycling human endometrium. Elife. 2017;6.

24. Warren LA, et al. Analysis of menstrual effluent: diagnostic potential for endometriosis. Mol Med. 2018;24(1):1.

25. Thiruchelvam U, et al. Natural Killer Cells: Key Players in Endometriosis. Am J Reprod Immunol. 2015;74(4):291–301.

26. Shih AJ, et al. Single-cell analysis of menstrual endometrial tissues defines phenotypes associated with endometriosis. BMC Med. 2022;20(1):315.

27. Vallvé-Juanico J, et al. The endometrial immune environment of women with endometriosis. Hum Reprod Update. 2019;25(5):564–591.

28. Vomstein K, et al. Biopsy-free profiling of the uterine immune system in patients with recurrent pregnancy loss and unexplained infertility. Reprod Biomed Online. 2023;47(2):103207.

29. Ma J, et al. Recurrent implantation failure: A comprehensive summary from etiology to treatment. Front Endocrinol (Lausanne). 2022;13:1061766.

30. Lucas ES, et al. Recurrent pregnancy loss is associated with a pro-senescent decidual response during the peri-implantation window. Commun Biol. 2020;3(1):37.

31. Li D, et al. The Role of Immune Cells in Recurrent Spontaneous Abortion. Reprod Sci. 2021;28(12):3303–3315.

32. Dimitriadis E, et al. Recurrent pregnancy loss. Nature Reviews Disease Primers. 2020;6(1):98.

33. Dekel N, et al. The Role of Inflammation for a Successful Implantation. American Journal of Reproductive Immunology. 2014;72(2):141–147.

34. Yockey LJ, and Iwasaki A. Interferons and Proinflammatory Cytokines in Pregnancy and Fetal Development. Immunity. 2018;49(3):397–412.

35. Zhou J, et al. Cytokine modulation and immunoregulation of uterine NK cells in pregnancy disorders. Cytokine & Growth Factor Reviews. 2025;81:40–53.

36. Ashkar AA, et al. Interferon gamma contributes to initiation of uterine vascular modification, decidual integrity, and uterine natural killer cell maturation during normal murine pregnancy. J Exp Med. 2000;192(2):259–270.

37. Ashkar AA, and Croy BA. Interferon-gamma contributes to the normalcy of murine pregnancy. Biol Reprod. 1999;61(2):493–502.

38. Wang W, et al. Single-cell transcriptomic atlas of the human endometrium during the menstrual cycle. Nat Med. 2020;26(10):1644–1653.

39. Vento-Tormo R, et al. Single-cell reconstruction of the early maternal-fetal interface in humans. Nature. 2018;563(7731):347–353.

40. Mani S, et al. Uterine macrophages and NK cells exhibit population and gene-level changes after implantation but maintain pro-invasive properties. Front Immunol. 2024;15:1364036.

41. Garcia-Alonso L, et al. Mapping the temporal and spatial dynamics of the human endometrium in vivo and in vitro. Nature Genetics. 2021;53(12):1698–1711.

42. Huhn O, et al. Distinctive phenotypes and functions of innate lymphoid cells in human decidua during early pregnancy. Nature Communications. 2020;11(1):381.

43. Strunz B, et al. Continuous human uterine NK cell differentiation in response to endometrial regeneration and pregnancy. Sci Immunol. 2021;6(56).

44. van der Molen RG, et al. Menstrual blood closely resembles the uterine immune micro-environment and is clearly distinct from peripheral blood. Hum Reprod. 2014;29(2):303–314.

45. Hewitt SC, et al. From cup to dish: how to make and use endometrial organoid and stromal cultures derived from menstrual fluid. Front Endocrinol (Lausanne). 2023;14:1220622.

46. Rosen Vollmar AK, et al. The menstrual cycle as a vital sign: a comprehensive review. F&S Reviews. 2025;6(1):100081.

47. Vacca P, et al. Regulatory role of NKp44, NKp46, DNAM-1 and NKG2D receptors in the interaction between NK cells and trophoblast cells. Evidence for divergent functional profiles of decidual versus peripheral NK cells. Int Immunol. 2008;20(11):1395-1405.

48. Feyaerts D, et al. NK cell receptor profiling of endometrial and decidual NK cells reveals pregnancy-induced adaptations. Front Immunol. 2024;15:1353556.

49. Gurbanova A, et al. Profiling NK cell receptor repertoire of women with idiopathic recurrent pregnancy loss. J Reprod Immunol. 2026;173:104803.

50. Okada H, et al. Progesterone enhances interleukin-15 production in human endometrial stromal cells in vitro. J Clin Endocrinol Metab. 2000;85(12):4765–4770.

51. Kitaya K, et al. IL-15 expression at human endometrium and decidua. Biol Reprod. 2000;63(3):683–687.

52. Jørgensen H, et al. Endometrial cytokines in patients with and without endometriosis evaluated for infertility. Fertil Steril. 2022;117(3):629–640.

53. Anton OM, et al. Trans-endocytosis of intact IL-15R&#x3b1;&#x2013;IL-15 complex from presenting cells into NK cells favors signaling for proliferation. Proceedings of the National Academy of Sciences. 2020;117(1):522–531.

54. Sergushichev AA. An algorithm for fast preranked gene set enrichment analysis using cumulative statistic calculation. *bioRxiv.* 2016:060012.

55. Borcherding N, et al. Mapping the immune environment in clear cell renal carcinoma by single-cell genomics. Communications Biology. 2021;4(1):122.

56. Jin S, et al. Inference and analysis of cell-cell communication using CellChat. Nature Communications. 2021;12(1):1088.

57. Gurbanova A, et al. Menstrual Effluent Derived Immune Cell Composition Is Distinct in Women Using Contraceptives: A Pilot Study. Am J Reprod Immunol. 2025;94(2):e70145.

58. Ivarsson MA, et al. Composition and dynamics of the uterine NK cell KIR repertoire in menstrual blood. Mucosal Immunol. 2017;10(2):322–331.

59. Becknell B, and Caligiuri MA. Interleukin-2, interleukin-15, and their roles in human natural killer cells. Adv Immunol. 2005;86:209–239.

60. Kanter J, et al. Hormonal stimulation reduces numbers and impairs function of human uterine natural killer cells during implantation. Human Reproduction. 2023;38(6):1047–1059.

61. Perera PY, et al. The role of interleukin-15 in inflammation and immune responses to infection: implications for its therapeutic use. Microbes Infect. 2012;14(3):247–261.

62. Ashkar AA, et al. Assessment of requirements for IL-15 and IFN regulatory factors in uterine NK cell differentiation and function during pregnancy. J Immunol. 2003;171(6):2937–2944.

63. Park M, et al. Macrophages: a double-edged sword in female reproduction and disorders. Experimental & Molecular Medicine. 2025;57(2):285–297.

64. Kim TS, et al. IFN-γ Induces IL-15 Trans-Presentation by Epithelial Cells via IRF1. J Immunol. 2022;208(2):338–346.

65. Burns GW, et al. Single-cell mapping of human endometrium and decidua reveals epithelial and stromal contributions to fertility. JCI Insight. 2026;11(2).

66. Boomsma CM, et al. Cytokine profiling in endometrial secretions: a non-invasive window on endometrial receptivity. Reprod Biomed Online. 2009;18(1):85–94.

67. Murphy SP, et al. Interferon Gamma in Successful Pregnancies. Biology of Reproduction. 2009;80(5):848–859.

68. Lash GE, et al. Interferon-γ inhibits extravillous trophoblast cell invasion by a mechanism that involves both changes in apoptosis and protease levels. The FASEB Journal. 2006;20(14):2512–2518.

69. Gamliel M, et al. Trained Memory of Human Uterine NK Cells Enhances Their Function in Subsequent Pregnancies. Immunity. 2018;48(5):951–962.e955.

70. van Mourik MS, et al. Embryonic implantation: cytokines, adhesion molecules, and immune cells in establishing an implantation environment. J Leukoc Biol. 2009;85(1):4–19.

71. Daware MB, et al. Reproductive toxicity of piperine in Swiss albino mice. Planta Med. 2000;66(3):231–236.

72. Comba C, et al. Role of inflammatory mediators in patients with recurrent pregnancy loss. Fertil Steril. 2015;104(6):1467–1474.e1461.

73. Akopians AL, et al. The Role of Inflammatory Pathways in Implantation Failure: Chronic Endometritis and Hydrosalpinges. Semin Reprod Med. 2015;33(4):298–304.

74. Ahn SH, et al. Immune-inflammation gene signatures in endometriosis patients. Fertil Steril. 2016;106(6):1420–1431.e1427.

75. Miller JE, et al. Interleukin-33 modulates inflammation in endometriosis. Sci Rep. 2017;7(1):17903.

76. Evans-Hoeker E, et al. Endometrial BCL6 Overexpression in Eutopic Endometrium of Women With Endometriosis. Reprod Sci. 2016;23(9):1234–1241.

77. Vallvé-Juanico J, et al. Deep immunophenotyping reveals endometriosis is marked by dysregulation of the mononuclear phagocytic system in endometrium and peripheral blood. BMC Med. 2022;20(1):158.

78. Pirtea P, et al. Endometrial causes of recurrent pregnancy losses: endometriosis, adenomyosis, and chronic endometritis. Fertil Steril. 2021;115(3):546–560.

79. Deryabin P, et al. The link between endometrial stromal cell senescence and decidualization in female fertility: the art of balance. Cell Mol Life Sci. 2020;77(7):1357–1370.

80. Rytkönen KT, et al. Decidualization of Human Endometrial Stromal Fibroblasts is a Multiphasic Process Involving Distinct Transcriptional Programs. Reprod Sci. 2019;26(3):323–336.

81. Delenko J, et al. Quercetin enhances decidualization through AKT-ERK-p53 signaling and supports a role for senescence in endometriosis. Reproductive Biology and Endocrinology. 2024;22(1):100.

82. Bai Y, et al. Possible roles of HLA-G regulating immune cells in pregnancy and endometrial diseases via KIR2DL4. Journal of Reproductive Immunology. 2020;142:103176.

83. Nikolakopoulou K, et al. An in vitro menstrual cycle using organoids captures epithelial cell transitions during menstruation and regeneration of the human endometrium. Cell Stem Cell. 2026;33(5):747-762.e748.

84. Molè MA, et al. Modeling human embryo implantation in vitro. Cell. 2026;189(1):87–105.e128.

85. Gnecco JS, et al. Organoid co-culture model of the human endometrium in a fully synthetic extracellular matrix enables the study of epithelial-stromal crosstalk. Med. 2023;4(8):554–579.e559.

86. Li SY, and DeMayo FJ. Revolutionizing Implantation Studies: Uterine-Specific Models and Advanced Technologies. Biomolecules. 2025;15(3).

87. Nayyar A, et al. Menstrual Effluent Provides a Novel Diagnostic Window on the Pathogenesis of Endometriosis. Front Reprod Health. 2020;2:3.

88. Mudge JM, et al. GENCODE 2025: reference gene annotation for human and mouse. Nucleic Acids Res. 2025;53(D1):D966-d975.

89. Dobin A, et al. STAR: ultrafast universal RNA-seq aligner. Bioinformatics. 2013;29(1):15–21.

90. Hao Y, et al. Integrated analysis of multimodal single-cell data. Cell. 2021;184(13):3573–3587.e3529.

91. Korsunsky I, et al. Fast, sensitive and accurate integration of single-cell data with Harmony. Nat Methods. 2019;16(12):1289–1296.

92. Vu TN, et al. Interferon-γ enhances the antifibrotic effects of pirfenidone by attenuating IPF lung fibroblast activation and differentiation. Respir Res. 2019;20(1):206.

93. Stocker L, et al. Identifying stably expressed housekeeping genes in the endometrium of fertile women, women with recurrent implantation failure and recurrent miscarriages. Scientific Reports. 2017;7(1):14857.

