## Supplemental Figures for "Uterine natural killer cells promote stromal inflammation and clearance during decidualization: a menstrual effluent-derived model"

### SUPPLEMENTAL MATERIALS

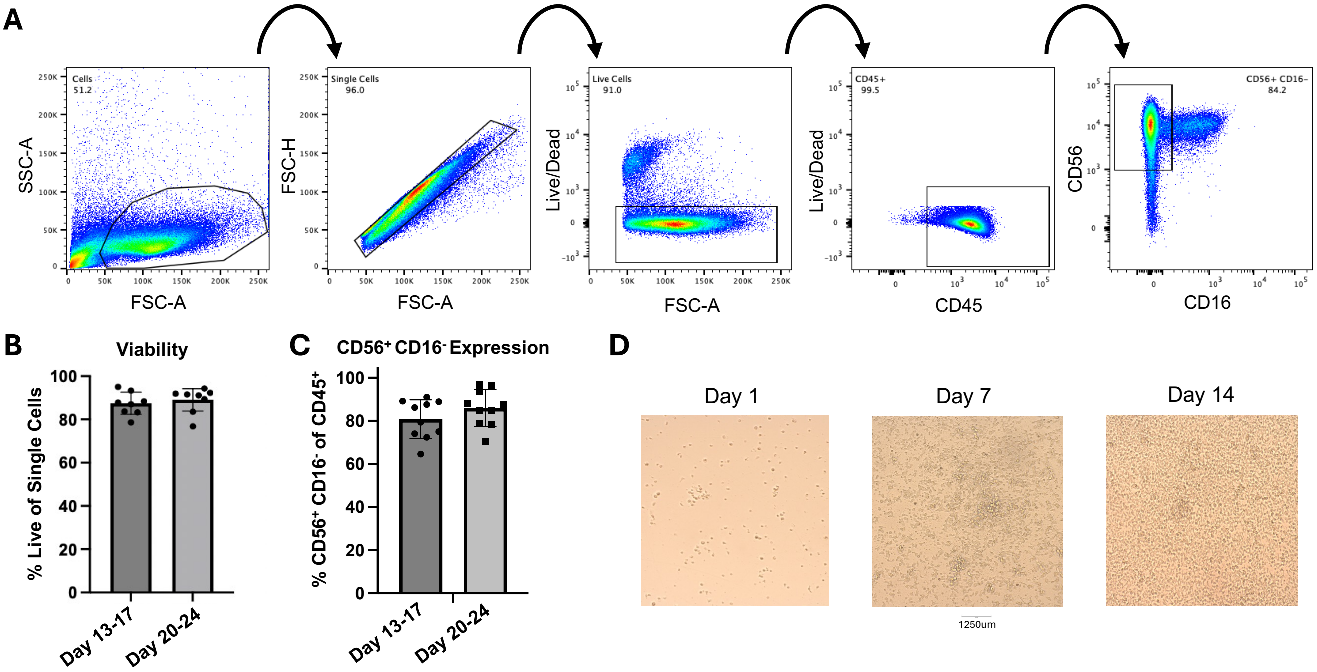


**Supplemental Figure 1: Extended uNK cell culture surface marker characterization. A)** Sample gating strategy to identify and characterize uNK cells by flow cytometry. **B)** Average proportion of live cells from the total single cells population in culture over time. Each data point represents an individual participant, total n = 10. **C)** Average proportion of $CD56^+$ $CD16^-$ uNK cells from the live $CD45^+$ population in culture over time. Each data point represents an individual participant, total n = 10. **D)** Representative images of uNK cell culture growth viewed by light microscopy at 4X magnification.

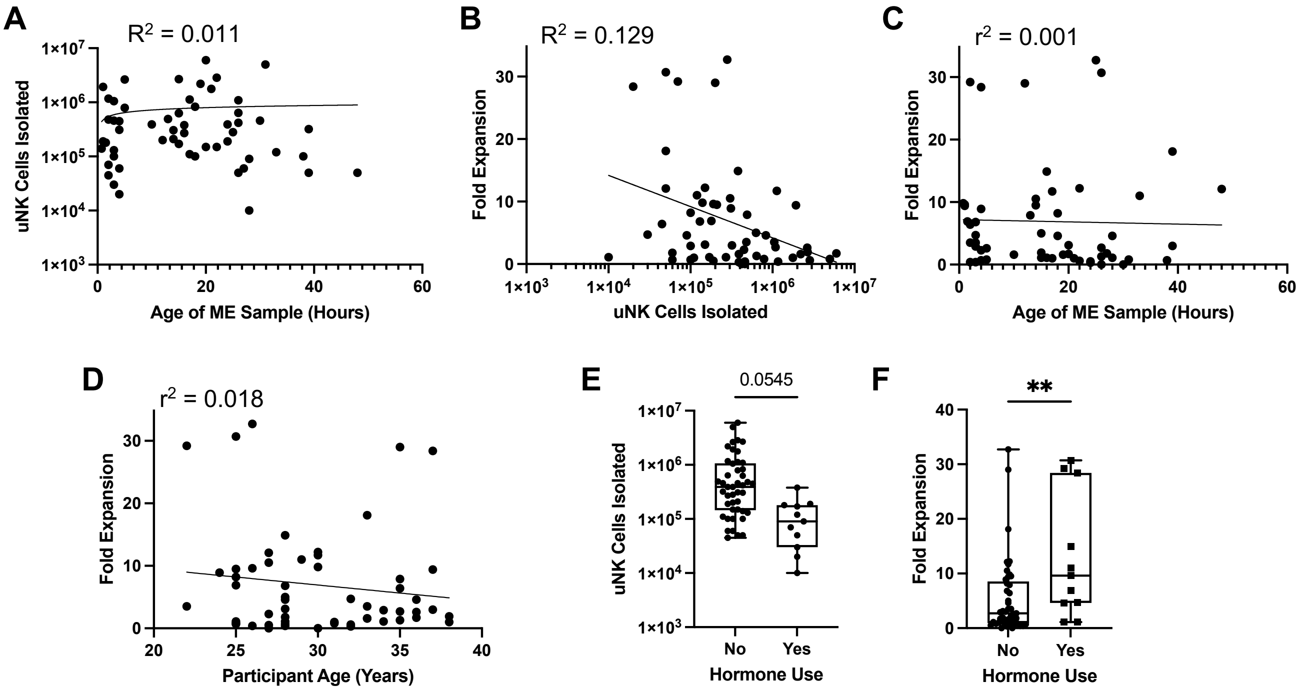



**Supplemental Figure 2: Correlation of patient characteristics with uNK cell isolation and expansion. A)** Correlation of the age of the ME sample at the time of processing and the number of uNK cells isolated fitted with a semi-log regression line. The age of an ME sample is the time from ME collection to the time of ME processing for cell isolation. **B)** Correlation of the number of uNK cells isolated with the fold expansion of samples fitted with a semi-log regression line. **C)** Correlation of the age of the ME sample at the time of processing and the fold expansion of uNK cells in culture fitted with a linear regression line. **D)** Correlation of the participant age (years) and the fold expansion of uNK cells in culture fitted with a linear regression line. **E)** Differences in the number of uNK cells isolated based on participant use of hormonal contraceptives during the menstrual cycle of ME collection. **F)** Differences in the fold expansion of uNK cells in culture based on participant use of hormonal contraceptives during the menstrual cycle of ME collection.

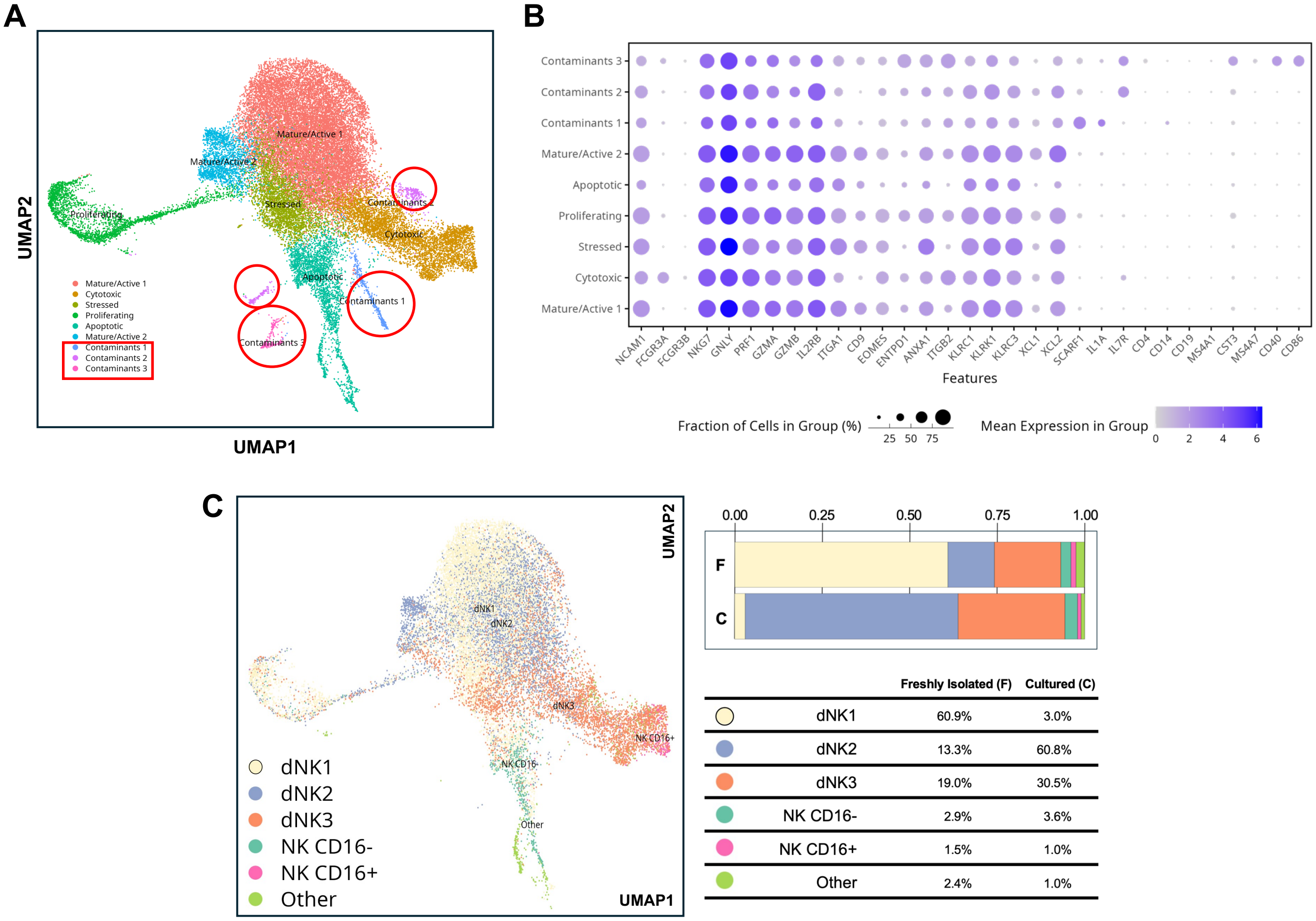


| | Freshly Isolated (F) | Cultured (C) |
| --- | --- | --- |
| dNK1 | 60.9% | 3.0% |
| dNK2 | 13.3% | 60.8% |
| dNK3 | 19.0% | 30.5% |
| NK CD16- | 2.9% | 3.6% |
| NK CD16+ | 1.5% | 1.0% |
| Other | 2.4% | 1.0% |

**Supplemental Figure 3: Extended analysis of freshly isolated vs cultured ME-derived uNK cell scRNAseq data. A)** Unfiltered UMAP showing all 32,851 cells without non-uNK contaminant clusters removed. 22,354 cells are from freshly isolated samples and 10,497 are from cultured samples. **B)** Dot plot showing log normalized expression of uNK cell associated genes and known non-uNK cell genes, without non-uNK contaminant clusters removed. **C)** UMAP of Vento Tormo et al. (1) first trimester decidua-derived reference dataset mapped dNK cell subset identities with map score >0.5. The bar charts and table (right) show the proportion of cells per condition in each reference cluster. F = freshly isolated, C = cultured.

**A**

| Gene Name |
| --- |
| ***GNLY*** |
| ***CTSW*** |
| ***PRF1*** |
| ***NKG7*** |
| ***EEF1A1*** |
| ***ACTB*** |
| ***TMSB4X*** |
| ***TMSB10*** |
| ***RPS12*** |
| ***GZMA*** |
| ***PFN1*** |
| ***IL2RB*** |
| ***RPS27*** |
| ***B2M*** |
| ***MTATP6P1*** |
| ***CD52*** |
| ***RPS11*** |
| ***ACTG1*** |
| ***SH3BGRL3*** |
| ***XCL2*** |
| ***TPT1*** |

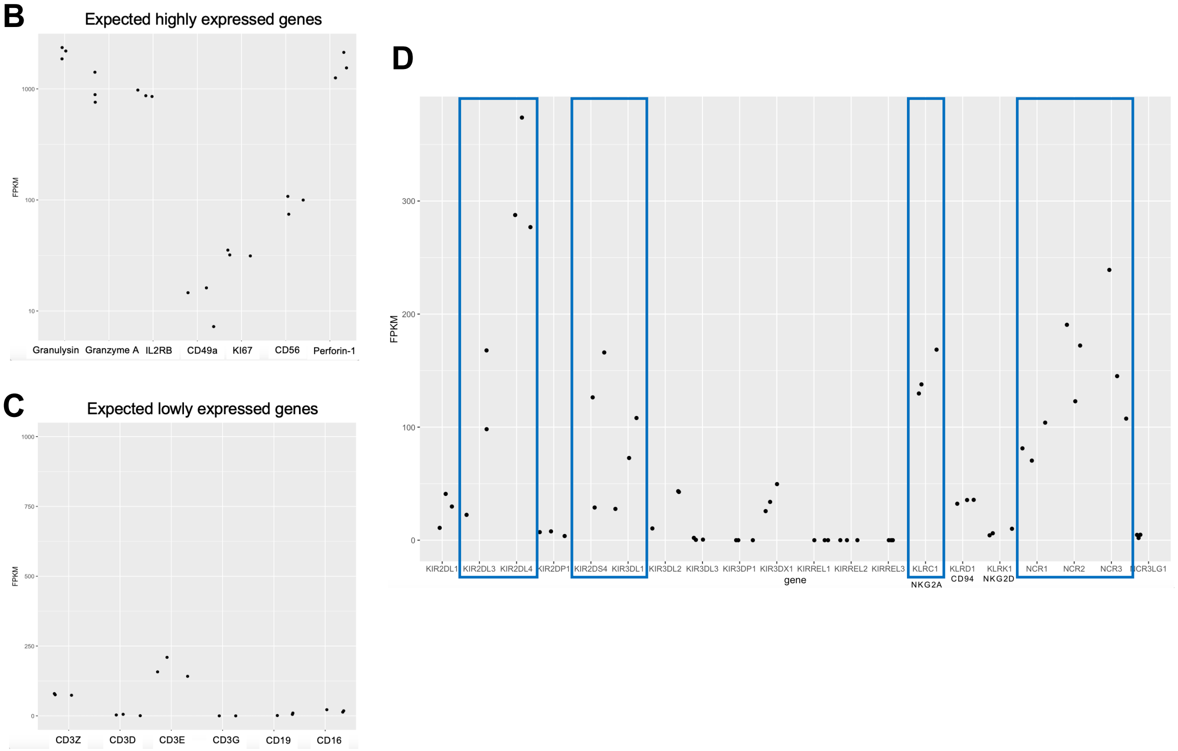



**Supplemental Figure 4: Assessment of ME-derived uNK cell phenotypes by bulk RNAseq. A)** Top 20 expressed genes by cultured uNK cells calculated by FPKM. Genes in red are known uNK cell associated genes identified in previous literature. **B)** Verification of genes known to be highly expressed in uNK cells. **C)** Verification of genes known to be lowly or non-expressed in uNK cells. **D)** Expression of KIR and NCR genes by each sample. Genes in blue boxes are highly expressed and/or have been previously identified as highly expressed in uNK cells.

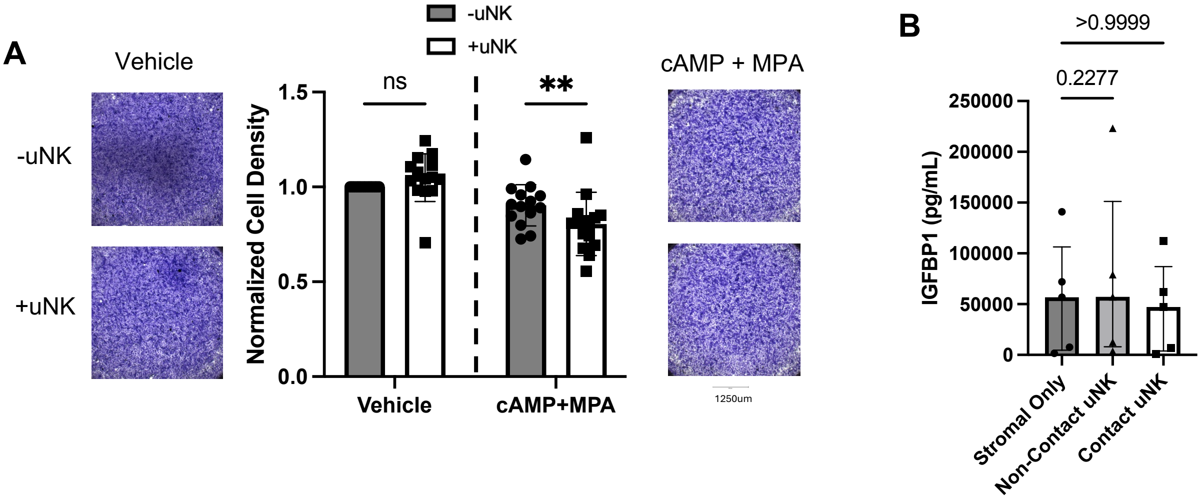


**Supplemental Figure 5: Additional analysis of uNK-eSC co-cultures. A)** Quantification and representative images of crystal violet stained eSCs with and without uNK cell co-culture, without IL-15 stimulation. Each data point represents an individual participant, and all uNK-eSC co-cultures used participant-matched uNK cells and eSCs. Total n = 14. 2 of the 14 samples were from participants using hormones during the cycle of ME collection. Data is shown as mean $\pm$ SD. **B)** Decidualization by eSCs cultured alone, eSCs co-cultured with uNK cells separated by a 0.4um Transwell insert (non-contact), and eSCs co-cultured with uNK cells in direct contact for 24 hours measured by IGFBP1 detected in cultures stimulated with IL-15. Total n = 5. Each data point represents an individual participant, and all uNK-eSC co-cultures used participant-matched uNK cells and eSCs. Data is presented as the median with IQR.

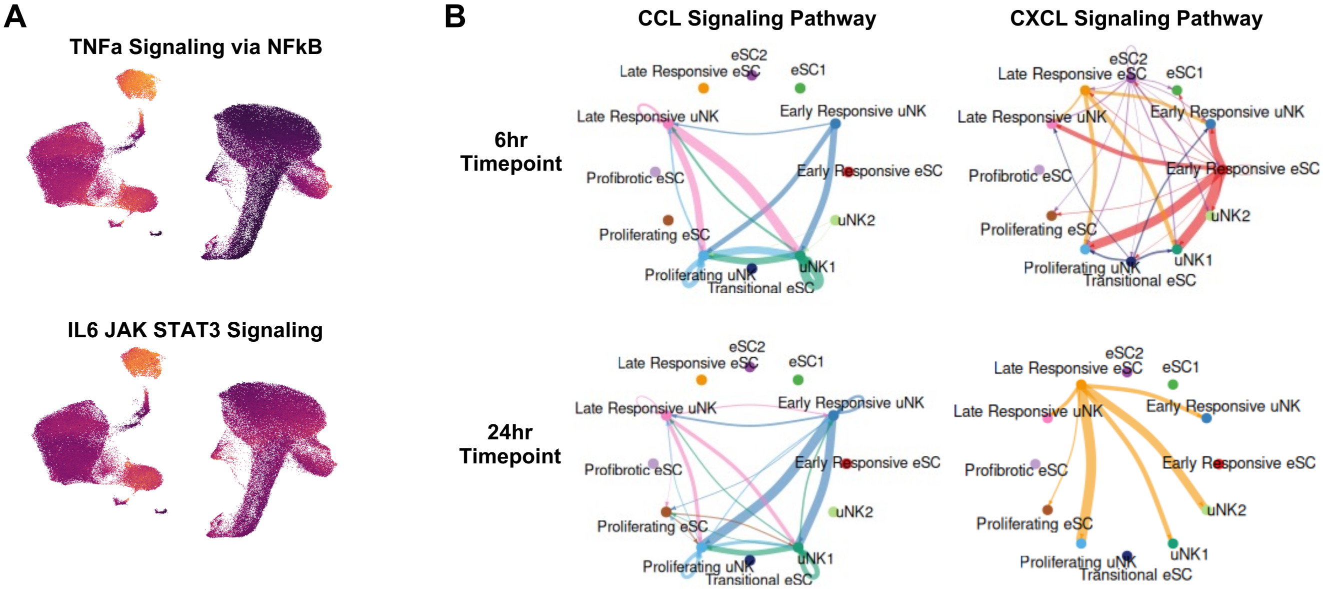


**Supplemental Figure 6: Additional analysis of eSC-uNK cell co-culture scRNAseq data. A)** Additional normalized enrichment scores calculated for individual cells with the escape package and projected onto UMAP plots. **B)** CellChat circle plots for the CCL and CXCL signaling pathways. Arrows originate at clusters expressing pathway ligands and point to clusters expressing pathway receptors. Thickness of the arrow represents strength of predicted communication.

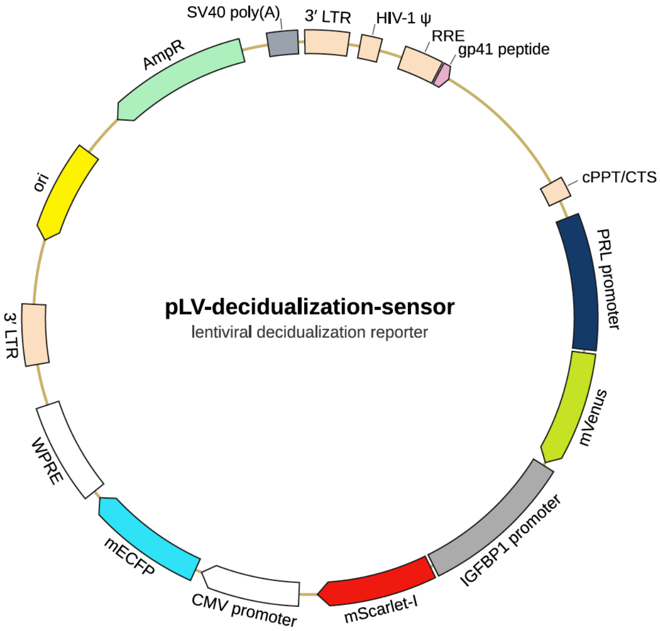


**Supplemental Figure 7:** Schematic map of the pLV-decidualization-sensor lentiviral reporter construct. Elements are shown in order and are not drawn to scale.

**Supplemental Video 1: Sample 1 Vehicle Treated Co-culture**

**Supplemental Video 2: Sample 1 Decidualized Co-culture**

**Supplemental Video 3: Sample 2 Vehicle Treated Co-culture**

**Supplemental Video 4: Sample 2 Decidualized Co-culture**

**Supplemental Video 5: Sample 3 Vehicle Treated Co-culture**

**Supplemental Video 6: Sample 3 Decidualized Co-culture**
